# Structural resolution of T-cell receptor specificity in AlphaFold 3 predictions

**DOI:** 10.64898/2026.12.03.770993

**Authors:** Amir Asiaee, Kuniko Hunter, Simon A. Mallal, Elizabeth J. Phillips, David A. Ostrov

**Affiliations:** Department of Biostatistics, Vanderbilt University Medical Center, Nashville, TN, 37232, USA; Division of Clinical Pharmacology, Department of Medicine, Vanderbilt University Medical Center, Nashville, TN, 37232, USA; Department of Medicine, Vanderbilt University Medical Center, Nashville, TN, 37232, USA; Institute for Immunology and Infectious Diseases, Murdoch University, Perth, WA, 6150, Australia; Department of Pathology, Immunology and Laboratory Medicine, University of Florida College of Medicine, Gainesville, FL, 32610, USA

## Abstract

AlphaFold 3 predicts 3D T-cell receptor (TCR)–peptide–human leukocyte antigen (HLA) structures, yet how finely it distinguishes true peptide targets remains unclear. Crossing two TCRs against two peptides on one HLA allele cancels receptor and peptide baseline scores. In repertoire benchmarks, those baseline offsets explain 36.5–68.5% of score variance. After removing them, AlphaFold’s overall confidence scores still pick matching pairs over decoys in 83–86% of 1,635 tests. When the TCR framework and HLA-B*27:05 are held fixed across 48 peptide-swapped tests, overall confidence (ipTM) performs at chance (AUROC 0.49). Instead, short-range (< 4.5 Å) CDR3–peptide contacts improve pairing predictions (+0.358 bits) beyond amino-acid chemistry. Across random seeds, more predicted contacts change on wild-type complexes (58.3%) than across 22 mutant crystal pairs (14.6%), and PDB templates bias CDR3 loops. These findings guide practical TCR–peptide ranking: use overall confidence for coarse screens, local contacts for fine peptide ranking, and multi-seed template-free runs for mutations.

---

Adaptive cellular immunity depends on an *αβ* T-cell receptor (TCR) recognizing a short antigenic peptide (epitope) presented inside the polymorphic groove of a major histocompatibility complex (MHC; human leukocyte antigen, HLA, in humans) molecule [1]. Predicting which peptide a TCR recognizes is central to identifying tumor- or pathogen-reactive receptors. It is also essential for screening engineered TCRs against off-target cross-reactivity on closely related self-peptides. Physically, engagement often proceeds in two structural layers. Inherited germline-encoded variable (*V*) loops (CDR1 and CDR2), shared across many receptors, dock onto the HLA helices, whereas somatically rearranged complementarity-determining region 3 (CDR3*α* and CDR3*β*) loops read the bulging peptide core. Predictors trained on TCR and peptide sequences learn strong patterns for well-studied epitopes [2, 3], but they struggle on unseen peptides [4, 5]. All-atom structure prediction promises to close that gap by reading specificity directly from 3D peptide–MHC (pMHC) presentation geometry [6, 7] and TCR–pMHC interface contacts [8].

Recent benchmarks applying AlphaFold 3 [9] to TCR–peptide–HLA (TCR–pHLA) screens [10–12] report strong separation between cognate binders and decoys using global interface metrics. These metrics summarize predicted complex quality across the interface. Interface predicted aligned error (ipAE) tracks predicted aligned error (PAE) across the interface, whereas interface predicted template modeling (ipTM) and its aligned-error refinement (ipSAE) [13] score overall geometry. Predicted DockQ2 (pDockQ2) [14] estimates docking accuracy. Follow-up methods refine scoring by denoising training labels [15], re-weighting PAE to reduce baseline receptor and pMHC offsets [16], or encoding docking and CDR3 pose coordinates in local reference frames [17]. Other approaches combine confidence, geometric, and sequence features [18], pool interface descriptors across AlphaFold 3 ensembles [19], or build multi-seed scaffolds to prioritize mutational free-energy changes (ΔΔ*G*) [20]. Yet a practical bench question remains open when two receptors encounter peptides on the same HLA allele. Does a high interface score identify the preferred peptide, or does it merely reflect a well-folded receptor, a compatible germline–HLA framework, a stably presented peptide [21], or a homologous crystal template supplied during prediction? Standard repertoire benchmarks obscure that distinction by pairing epitope-curated database positives [22] with computationally constructed decoys [4, 10]. Because most positive receptors appear with only a single cognate peptide, a receptor or peptide that scores well on average looks specific even without partner preference. As documented in structural PAE scoring [8] and formalized in two-way fixed-effects network models that separate node baselines from pairwise interactions [23, 24], that design confounds true partner recognition with baseline propensities.

Here, we answer this question using crossed 2×2 comparisons—testing two TCRs against two pHLA complexes in all four pairings on a shared HLA allele. We apply this design across four progressively tighter structural tiers: repertoire, fixed-scaffold (isogenic), soluble biophysical, and crystallographic (Figure 1; Table 1). Crossing two receptors against two pHLA complexes on one HLA allele cancels additive receptor, ligand, and constant germline–HLA baselines identically. First, at the repertoire tier, we analyze the Woods–Altin [10] and IMMREP23 [4, 12] TCR–pHLA benchmarks. We project AlphaFold 3 scores onto the bipartite cycle space—the closed-loop score contrasts remaining after subtracting jointly fitted receptor and pHLA main effects. This projection quantifies additive and germline-linked background variance and tests whether global confidence recovers cognate pairings inside 2 × 2 tetrads on a shared HLA allele. Second, at the fixed-scaffold tier, we hold HLA-B*27:05 and the germline TCR scaffold completely constant in the Wang–Garcia B27 yeast-display library [25]. Because the shared docking framework cannot vary, we test whether global confidence saturates and whether local < 4.5 Å CDR3–peptide contacts sharpen tetrad predictions beyond sequence chemistry (charge, hydrophobicity, and residue size). Third, at the soluble biophysical tier, we evaluate purified surface plasmon resonance (SPR) double-mutant cycles from ATLAS [26, 27], interface mutagenesis from SKEMPI-TCR [28], and explicit-solvent molecular dynamics (MD) trajectories from DynaTPH [29]. These cohorts anchor binding energy to buried short-range contacts and test whether local geometry predicts non-additive coupling free energy between paired mutations in solution. Fourth, at the atomic coordinate tier, we audit 22 TCR3d crystal mutant pairs by Protein Data Bank (PDB) release date relative to AlphaFold 3’s training cutoff [30, 31]. We run paired predictions with and without structural templates, calibrated against repeated predictions of three wild-type reference complexes across multiple random seeds, to test whether predicted mutant shifts exceed AlphaFold 3’s own run-to-run variation.

**Fig. 1:**
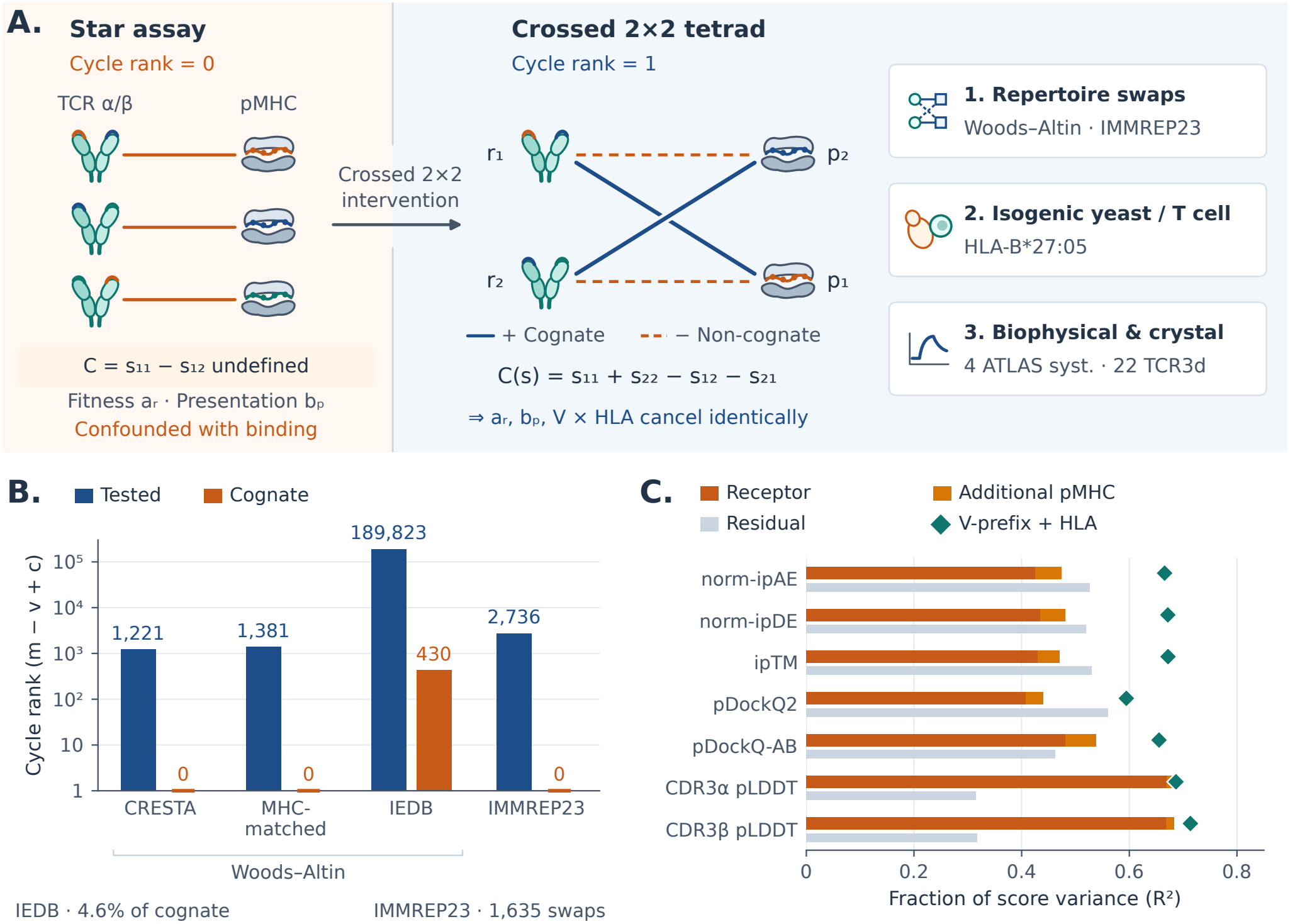
Bipartite cycle rank isolates TCR–pHLA score contrasts from marginal and scaffold offsets. **A**. Schematic comparing an unidentifiable star assay (cycle rank 0, where receptor folding competence *a*_*r*_ and pHLA presentation stability *b*_*p*_ confound individual edge scores) against a crossed 2 × 2 tetrad comparison (cycle rank 1, canceling *a*_*r*_, *b*_*p*_, and constant germline *V* -gene × HLA offsets *ϕ*_*g*(*r*),*h*_0__). Comparisons span four tiers: repertoire, isogenic, soluble thermodynamic (13 folded A6 cycles), and crystallographic (22 TCR3d pairs). **B**. Graph cycle rank (*m* − *v* + *c*) of tested (all scored) versus cognate-only subgraphs across the Woods–Altin and IMMREP23 cohorts. **C**. Variance decomposition (*R*^2^) of AlphaFold 3 confidence scores across 3,484 IMMREP23 pairs into receptor-only and incremental pHLA additive effects (stacked bars), cycle residuals (gray bars), and in-sample germline *V* -prefix plus HLA groupings (diamonds). Seven of nine decomposed metrics are shown; high-quality docking probability *P* (HQ), maximum ipTM (ipTM-max), adjusted *R*^2^, and out-of-fold *R*^2^ appear in Document S1, Table S2.

**Table 1:**
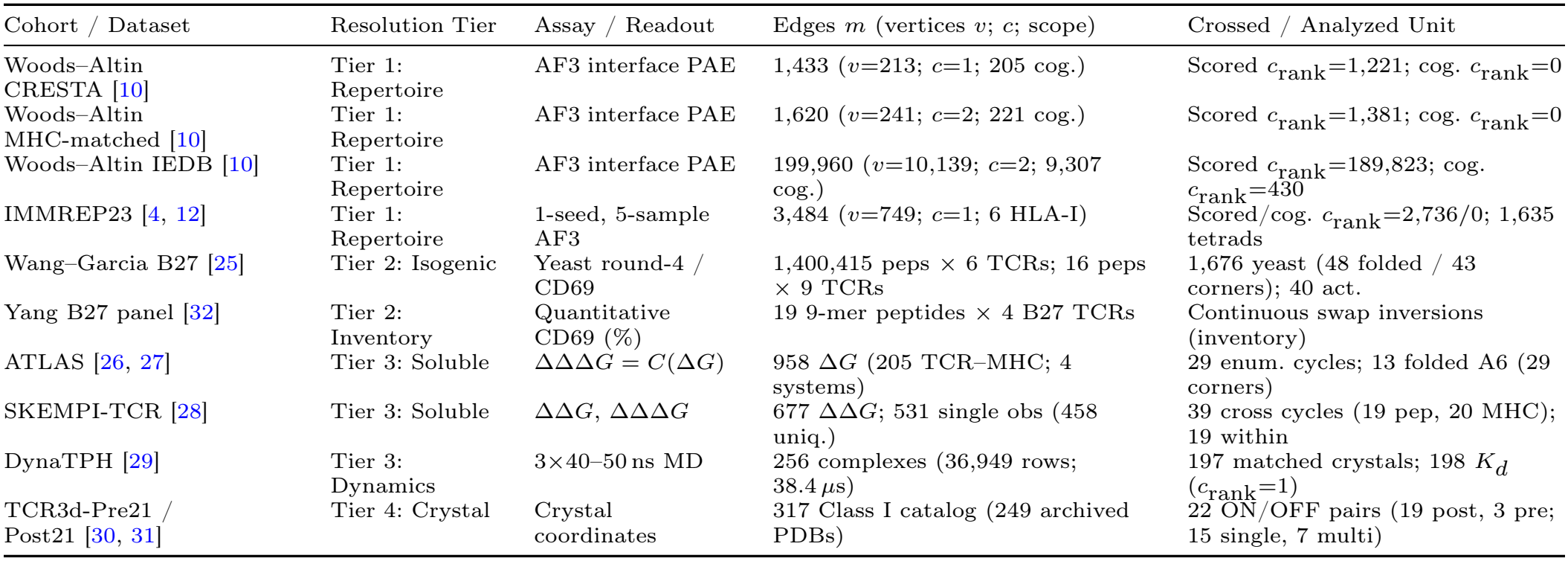
Cohort inventory and analyzed units across four structural resolution tiers. Cycle rank equals *c*_rank_ = *m* − *v* + *c* on the bipartite graph (*m* edges, *v* vertices, *c* components). Repertoire benchmarks combine positive edges (cog., cognate) with computational decoys; isogenic yeast and T-cell cohorts measure functional reactivity (act., cataloged activation tetrads not structurally modeled; CD69, T-cell activation marker); soluble cohorts measure equilibrium Δ*G* or *K*_*d*_; and TCR3d pairs supply experimental crystal coordinates evaluated under template-enabled (ON) versus template-ablated (OFF) modes. Abbreviations: AF3, AlphaFold 3; PAE, predicted aligned error; peps, peptides; enum., enumerated; obs., observations; uniq., unique.

| Cohort / Dataset | Resolution Tier | Assay / Readout | Edges *m* (vertices *v*; *c*; scope) | Crossed / Analyzed Unit |
|---|---|---|---|---|
| Woods–Altin CRESTA [10] | Tier 1: Repertoire | AF3 interface PAE | 1,433 (*v*=213; *c*=1; 205 cog.) | Scored *c*<sub>rank</sub>=1,221; cog. *c*<sub>rank</sub>=0 |
| Woods–Altin MHC-matched [10] | Tier 1: Repertoire | AF3 interface PAE | 1,620 (*v*=241; *c*=2; 221 cog.) | Scored *c*<sub>rank</sub>=1,381; cog. *c*<sub>rank</sub>=0 |
| Woods–Altin IEDB [10] | Tier 1: Repertoire | AF3 interface PAE | 199,960 (*v*=10,139; *c*=2; 9,307 cog.) | Scored *c*<sub>rank</sub>=189,823; cog. *c*<sub>rank</sub>=430 |
| IMMREP23 [4, 12] | Tier 1: Repertoire | 1-seed, 5-sample AF3 | 3,484 (*v*=749; *c*=1; 6 HLA-I) | Scored/cog. *c*<sub>rank</sub>=2,736/0; 1,635 tetrads |
| Wang–Garcia B27 [25] | Tier 2: Isogenic | Yeast round-4 / CD69 | 1,400,415 peps × 6 TCRs; 16 peps × 9 TCRs | 1,676 yeast (48 folded / 43 corners); 40 act. |
| Yang B27 panel [32] | Tier 2: Inventory | Quantitative CD69 (%) | 19 9-mer peptides × 4 B27 TCRs | Continuous swap inversions (inventory) |
| ATLAS [26, 27] | Tier 3: Soluble | ΔΔΔ*G* = *C*(Δ*G*) | 958 Δ*G* (205 TCR–MHC; 4 systems) | 29 enum. cycles; 13 folded A6 (29 corners) |
| SKEMPI-TCR [28] | Tier 3: Soluble | ΔΔ*G*, ΔΔΔ*G* | 677 ΔΔ*G*; 531 single obs (458 uniq.) | 39 cross cycles (19 pep, 20 MHC); 19 within |
| DynaTPH [29] | Tier 3: Dynamics | 3×40–50 ns MD | 256 complexes (36,949 rows; 38.4 *µ*s) | 197 matched crystals; 198 *K*<sub>*d*</sub> (*c*<sub>rank</sub>=1) |
| TCR3d-Pre21 / Post21 [30, 31] | Tier 4: Crystal | Crystal coordinates | 317 Class I catalog (249 archived PDBs) | 22 ON/OFF pairs (19 post, 3 pre; 15 single, 7 multi) |

## Results

### Bipartite cycle rank isolates partner-specific score contrasts from receptor, peptide, and scaffold offsets

To separate peptide-specific pairing from baseline folding and docking propensity, we model each AlphaFold 3 score *s*_*rp*_ for receptor *r* and pHLA ligand *p* as

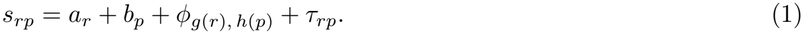

Here *a*_*r*_ captures additive receptor folding competence and *b*_*p*_ captures additive pHLA presentation stability. The term *ϕ*_*g*(*r*), *h*(*p*)_ captures docking compatibility between the germline *V* -domain *g*(*r*) and the HLA allele *h*(*p*), while *τ*_*rp*_ is the partner-specific interaction. To isolate *τ*_*rp*_, we represent any screen as a bipartite graph *G* = (*V*_*R*_, *V*_*P*_ , *E*) linking *n*_*R*_ receptors to *n*_*P*_ pHLA ligands across *m* scored pairs. The graph has *v* = *n*_*R*_ + *n*_*P*_ vertices, *c* connected components, and edge–vertex incidence matrix *A* ∈ {0, 1}^*m*×*v*^. In two-way fixed-effects and tetrad logistic network models [23, 24], additive receptor and pHLA baselines (*a*_*r*_, *b*_*p*_) consume *k* = *v* − *c* degrees of freedom across the connected components (Proposition S1, Document S1, Section S1). Subtracting jointly fitted receptor and pHLA main effects via orthogonal projection Π_cyc_ onto the left nullspace ker(*A*^⊤^) removes (*a*_*r*_, *b*_*p*_) identically. What remains is a space of closed-loop cycle contrasts with dimension *c*_rank_(*G*) = *m*−*v*+*c* (Figure 1A). On star assays that pair one epitope per TCR (*m* = *v* − *c*), cycle rank is zero and additive baselines absorb the entire score vector. Now consider a matched 2 × 2 tetrad crossing (*r*_1_, *r*_2_) with (*p*_1_, *p*_2_) on one fixed HLA allele *h*_0_. Because *h*_0_ is fixed, the scaffold term 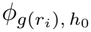 depends only on receptor *r*_*i*_. Writing 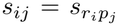, the alternating sum *C*(*s*) = *s*_11_ + *s*_22_ − *s*_12_ − *s*_21_ cancels *a*_*r*_, *b*_*p*_, and constant 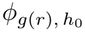 identically, leaving *C*(*s*) = *C*(*τ*) (Corollary S1; Document S1, Table S1). Note that *c*_rank_(*G*) counts linearly independent cycle contrasts rather than biological replicates: a six-edge loop (C_6_) gives *c*_rank_ = 1 with zero 2 × 2 tetrads, whereas many enumerated tetrads can reuse shared corners.

We first asked whether existing repertoire benchmarks contain closed loops among experimentally verified binders or only through decoys. We applied cycle projection to three Woods–Altin panels—the cross-reactive TCR benchmark (CRESTA), an MHC-matched panel, and the Immune Epitope Database (IEDB) repertoire screen—alongside IMMREP23 (Figure 1B–C; Table 1). Full scored graphs attained high cycle ranks: 1,221 in CRESTA, 1,381 in the MHC-matched panel, 2,736 in IMMREP23, and 189,823 in IEDB. Those loops arise because computational decoys cross-pair existing receptors and pHLAs across the graph. By contrast, subgraphs restricted to experimentally observed cognate pairs had cycle rank zero in CRESTA, the MHC-matched panel, and IMMREP23. Only the large Woods–Altin IEDB cognate graph retained positive cycle rank (*c*_rank_ = 430 across 9,307 positive pairs, or 4.6% independent loop contrasts per cognate pair). This sparsity shows how few independent closed contrasts exist among recorded cognate pairs.

Next, we quantified how much raw AlphaFold 3 score variance sits in additive receptor, pHLA, and germline–HLA baselines (Figure 1C; Document S1, Table S2). Across the Woods–Altin panels, additive baselines absorbed 42.0% to 45.8% of variance in negative ipAE (sign-reversed so higher values favor binding). They also absorbed 36.5% of variance in ipTM on CRESTA, the only Woods–Altin panel reporting ipTM. Across all nine IMMREP23 confidence metrics—spanning docking quality, template and alignment errors, and CDR3 loop confidence (Methods)—additive baselines absorbed 43.9% to 68.5% of raw variance. To test whether receptors or pHLAs drive these offsets, we fitted separate receptor-only and pHLA-only models. Because receptors and pHLAs are unevenly paired on these graphs, the two single-factor variances overlap and do not sum to the joint *R*^2^. Receptor identity dominated additive variance in IMMREP23 (40.8% to 67.0% versus 2.4% to 9.7% for pHLA alone) and Woods–Altin IEDB (32.2% versus 12.8%). In CRESTA, pHLA baselines exceeded receptor baselines (25.1% versus 18.2%). To proxy germline–HLA effects (*ϕ*_*g*(*r*),*h*(*p*)_) from IMMREP23 sequences, we next grouped the 3,484 pairs jointly by HLA allele and germline sequence prefix—the leading 75 residues of each TCR chain, spanning the germline *V*-domain upstream of CDR3—yielding 1,455 categories. Just over half of those categories contained a single pair (759 of 1,455, or 52.2%), leaving 2,725 pairs in multi-pair groups. In-sample 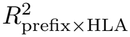 ranged from 48.7% to 71.3% across the nine metrics, exceeding the 41.7% expected from isotropic noise for 1,455 group means across 3,484 pairs. Adjusting for group degrees of freedom yielded adjusted *R*^2^ from 11.9% to 50.8%, peaking at 50.8% for CDR3*β* predicted local distance difference test (pLDDT) and 30.4% for pDockQ2. Leave-one-pair-out cross-validated *R*^2^ across the 2,725 pairs in multi-pair groups spanned −0.4% to 35.5%, again highest for CDR3*β* pLDDT (35.5%) and pDockQ2 (15.4%; Document S1, Table S2). Substantial variation in raw AlphaFold 3 scores—including CDR3*β* pLDDT—therefore tracks additive baselines and germline prefix–HLA groupings. Whether removing that background preserves cognate discrimination is a separate question, which cycle projection and 2 × 2 tetrads test directly.

### Coarse repertoire tetrads preserve global confidence discrimination with divergent AUROC and precision

At the repertoire scale, we tested whether discrimination between cognate binders and decoys persists after subtracting additive baselines. We compared raw scores against orthogonal cycle residuals using both area under the receiver operating characteristic curve (AUROC) and average precision (AP), which is sensitive to class imbalance (Figure 2A; Document S1, Table S2). In CRESTA and the MHC-matched panel, additive baselines of negative ipAE alone performed near chance (0.542 and 0.527 AUROC). Relative to raw negative ipAE, cycle residuals raised AUROC in CRESTA from 0.764 to 0.777 while lowering AP from 0.491 to 0.463. In the MHC-matched panel, residuals raised both AUROC (0.743 to 0.768) and AP (0.324 to 0.414). By contrast, in the sparser Woods–Altin IEDB graph, subtracting baselines lowered both AUROC (0.640 to 0.618) and AP (0.138 to 0.068). In IMMREP23 (3,484 pairs summarized across one seed and five diffusion samples per pair), subtracting baselines improved pDockQ2 AUROC from 0.714 to 0.734 but lowered ipTM AUROC from 0.718 to 0.695. Across all nine IMMREP23 metrics, removing baselines reduced AP (for example, pDockQ2 AP fell from 0.436 to 0.373; Document S1, Table S2). Reporting AUROC and AP together clarifies this trade-off. Subtracting additive baselines preserves or modestly shifts global rank ordering, yet it compresses top-ranked precision whenever baseline receptor or peptide frequencies covary with cognate prevalence.

**Fig. 2:**
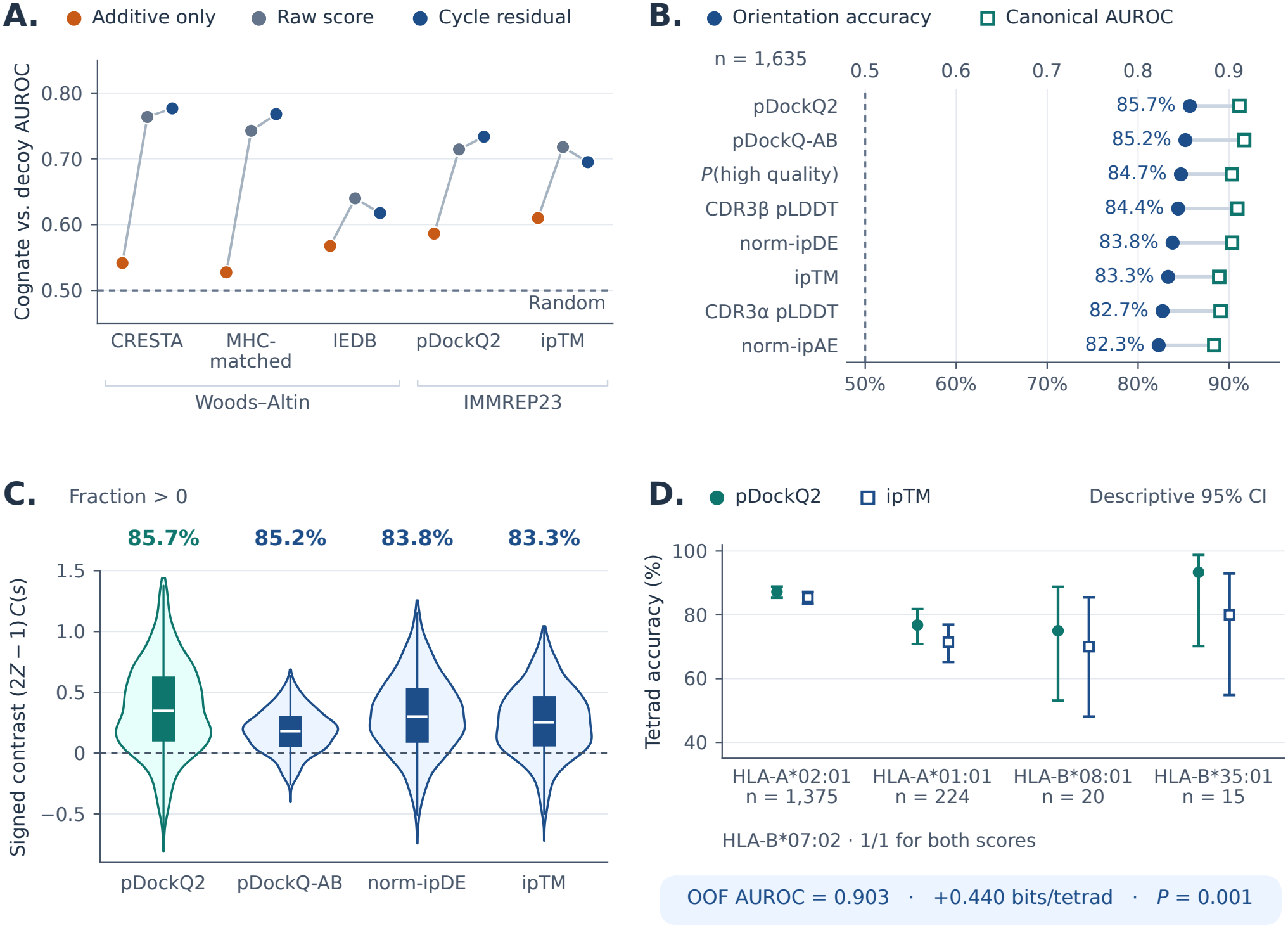
Cycle residualization and 1,635 same-HLA tetrads preserve coarse decoy discrimination after canceling marginal offsets. **A**. Discrimination between cognate binders and computational decoys (AUROC) for additive main effects alone, raw uncentered AlphaFold 3 scores, and orthogonal cycle residuals across Woods–Altin and IMMREP23 panels (paired AP values in Document S1, Table S2). **B**. Ranking of eight non-collinear AlphaFold 3 confidence metric families by orientation accuracy and canonical AUROC across 1,635 same-HLA 2 × 2 tetrads in IMMREP23. **C**. Distributions of signed tetrad contrasts (2*Z*_*t*_ − 1)*C*(*s*) (where *Z*_*t*_ ∈ {0, 1} indicates diagonal versus anti-diagonal cognate orientation) with median, interquartile range, and fraction strictly positive. **D**. Same-HLA tetrad accuracy across the four HLA-I alleles with *n* ≥ 15 tetrads (among six HLA-I alleles in IMMREP23, five yield tetrads totaling 1,634 across these four alleles plus one HLA-B*07:02 tetrad) with descriptive binomial 95% Wilson intervals and out-of-fold performance across 279 non-overlapping cross-validation folds (canonical AUROC 0.903, symmetrized AUROC 0.913, +0.440 bits per tetrad above chance, *P* = 0.001 across 1,000 permutations).

To cancel germline–HLA offsets 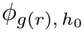 alongside *a*_*r*_ and *b*_*p*_, we extracted all 1,635 crossed 2 × 2 tetrads with opposite diagonal pairings in IMMREP23 that share a single HLA allele. Each discordant tetrad places two cognate pairs on one diagonal and two computational decoys on the opposite diagonal; together, these tetrads reuse 549 distinct receptor–pHLA corners (Document S1, Table S3). We coded diagonal cognate orientation by *Z*_*t*_ ∈ {0, 1}, with *Z*_*t*_ = 1 for cognate (*r*_1_, *p*_1_), (*r*_2_, *p*_2_) and *Z*_*t*_ = 0 for cognate (*r*_1_, *p*_2_), (*r*_2_, *p*_1_). Individual confidence metrics consistently produced positive signed contrasts (2*Z*_*t*_ − 1)*C*(*s*) > 0 relative to chance, favoring annotated pairings (Figure 2B–C). Because canonical AUROC depends on arbitrary vertex ordering, we report both canonical AUROC and a symmetrized AUROC invariant to swapping receptor or peptide labels (Methods). Setting aside ipTM-max, which tracks mean ipTM, reduces the nine decomposed IMMREP23 metrics to eight non-redundant families for single-metric ranking. Taken individually, pDockQ2 led on tetrad accuracy at 85.7% (0.911 canonical AUROC; 0.921 symmetrized AUROC). The score pDockQ-AB (computed across chains A and B) led on AUROC at 0.917 canonical and 0.925 symmetrized (85.2% accuracy). Global ipTM achieved 83.3% accuracy (0.889 canonical, 0.907 symmetrized AUROC). Across individual HLA grooves with *n* ≥ 15 tetrads, pDockQ2 accuracy ranged from 87.2% on HLA-A*02:01 to 76.8% on HLA-A*01:01 (Figure 2D). We next asked whether combining confidence metrics improves held-out orientation prediction without leakage across reused corners. Pairing mean and extreme diffusion-sample summaries (minimum ipAE alongside maximum ipTM) with the remaining six metrics yielded ten features for an *L*_2_-regularized conditional logistic classifier. We evaluated this classifier across 279 vertex-disjoint folds audited for zero receptor, peptide, or corner overlap (Methods). This cross-validated model reached 0.903 canonical AUROC, 0.913 symmetrized AUROC, and 84.2% accuracy. It delivered a held-out log-score gain of +0.440 bits per tetrad above chance, where a perfect predictor yields +1.0 bit (*P* = 0.001 across 1,000 permutations; Figure 2D). Global AlphaFold 3 confidence—including ipTM at 0.907 symmetrized AUROC—therefore recovers annotated pairings against computational decoys across diverse receptors on a shared HLA allele. We next tested the same score when receptor scaffold diversity is removed entirely on experimentally measured tetrads.

### Fixing the HLA groove and germline scaffold exposes global confidence saturation and local contact gain

At the fixed-scaffold tier, we tested what happens when the HLA groove and germline TCR scaffold are held completely constant. We analyzed the Wang–Garcia B27 yeast-display library, where HLA-B*27:05, *β*_2_-microglobulin, and the TRAV21/CDR3*α* chain remain invariant across six TRBV9 CDR3*β* variants [25]. From 1,676 crossed library tetrads spanning 181 peptides with opposite yeast-enrichment preferences, we folded 53 structural corners covering 10 peptides. Of those 53 corners, 43 distinct corners across 6 TCR variants and 9 participating peptides formed 48 complete 2 × 2 tetrads (Figure 3A; Document S1, Table S4). This folded subgraph contains *v* = 15 vertices and has cycle rank *c*_rank_ = 43 − 15 + 1 = 29. Grouping the 9 peptides by sequence similarity yielded 5 peptide motif clusters and 6 observed unordered pairs of clusters. Because variant 19.2C5 appears in all 48 folded tetrads (paired in 12, 12, 10, 8, and 6 tetrads with its five partners), splits with non-overlapping receptors are impossible. We therefore held out peptide motif clusters to test generalization to unseen motifs. Under this cross-validated design, we compared three models (Methods). The 15-feature baseline *B* combines 12 global confidence and docking-pose descriptors (such as ipTM, PAE, and docking angles) with 3 sequence chemistry products (charge, hydrophobicity, and molecular weight). A sequence-only comparator uses just those 3 sequence features, while the full model *B* ∪ *F* adds 14 local < 4.5 Å CDR3–peptide contact features (*F* , such as heavy-atom, nonpolar, and peptide-bulge contacts).

**Fig. 3:**
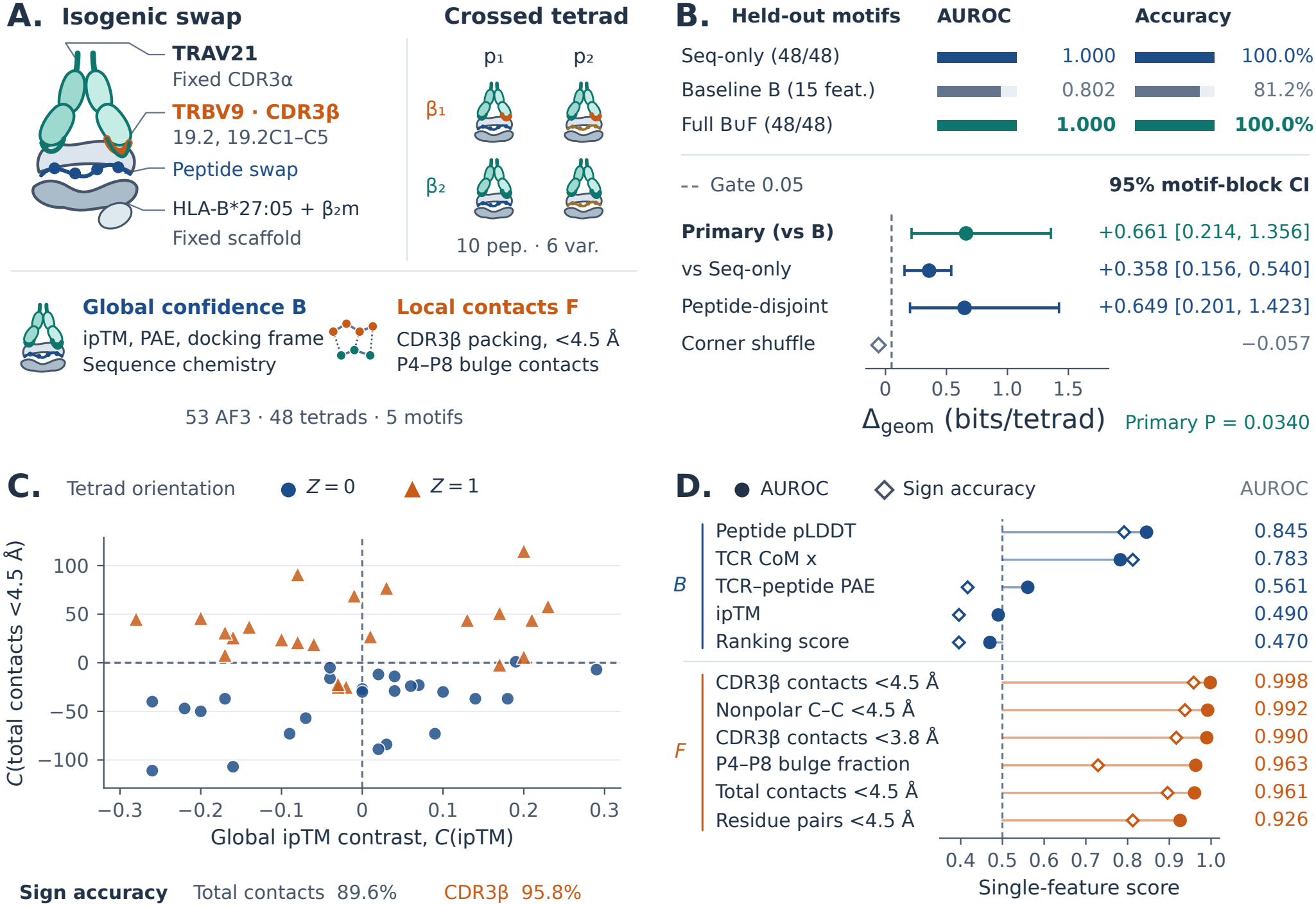
Local < 4.5 Å CDR3–peptide contacts sharpen fixed HLA-B*27:05 tetrad log-scores beyond global confidence and sequence chemistry. **A**. Isogenic experimental design holding HLA-B*27:05, *β*_2_-microglobulin, and TRAV21/CDR3*α* invariant while crossing six CDR3*β* variants against peptides from 1,676 library tetrads (53 folded corners covering 10 peptides; 48 crossed 2 × 2 tetrads across 9 participating peptides, 43 distinct corners, and 5 peptide motif clusters). **B**. Out-of-fold symmetrized AUROC and paired comparative log-score gain Δ_bits_ in bits per tetrad (Δ_geom_ for *B* ∪ *F* versus *B*) across models. Both the three-feature sequence-only comparator and the full model with local contacts (*B* ∪ *F*) classify 48/48 tetrads (AUROC 1.000), compared with 39/48 (AUROC 0.802) for the 15-feature baseline *B*. Adding local contacts delivers +0.358 bits over sequence-only (motif-pair block 95% CI [0.156, 0.540], exact *P* = 0.0156, Monte Carlo *P* = 0.015) and +0.661 bits over *B* (95% CI [0.214, 1.356], exact *P* = 0.0312, Monte Carlo *P* = 0.034), shown alongside per-peptide disjoint cross-fitting and corner-shuffle placebo controls over 25 seeds (AlphaFold 3-only baseline in Document S1, Table S4). **C**. Joint distribution of global ipTM tetrad contrasts versus total < 4.5 Å CDR3–peptide contact contrasts across the 48 crossed tetrads (sign accuracy 89.6% for total contacts versus 95.8% for CDR3*β* contacts). **D**. Univariate tetrad AUROC and sign accuracy comparing baseline descriptors (*B*, including the variable-domain center-of-mass coordinate CoM *x*) and local < 4.5 Å contact topology (*F*).

On these fixed-scaffold tetrads, global ipTM performed at chance (0.490 symmetrized AUROC, compared with 0.907 in IMMREP23; Document S1, Table S5). The 12 AlphaFold 3 confidence and docking-pose descriptors alone, without sequence chemistry, reached 0.734 symmetrized AUROC (Document S1, Table S4). Combining those 12 descriptors with the 3 CDR3*β*×peptide sequence chemistry products in baseline *B* classified 39 of 48 tetrads (81.2%; symmetrized AUROC 0.802, +0.054 bits over chance). By contrast, the 3 sequence chemistry features alone classified all 48 tetrads with symmetrized AUROC 1.000 and +0.357 bits over chance. Baseline *B* trailed sequence-only because the 12 weakly informative global descriptors dilute the sequence signal under *L*_2_ regularization at *n* = 48. Adding the 14 local < 4.5 Å CDR3–peptide contact features (*F*) to baseline *B* also classified all 48 tetrads (symmetrized AUROC 1.000). Because binary accuracy and AUROC are already saturated at 100%, we compared mean held-out log-scores in bits per tetrad, which reward higher probability assigned to the true orientation above a 50/50 coin flip (perfect predictor +1.0 bit). Adding local contacts raised the log-score to +0.715 bits per tetrad over chance. This full model delivered a paired held-out gain of Δ_geom_ = +0.661 bits per tetrad over baseline *B*, isolating the local contact features *F* , and +0.358 bits per tetrad over sequence-only (Methods; Document S1, Table S4). Both gains remained positive when resampling across the six motif-pair fold blocks. Over baseline *B*, the 95% CI was [0.214, 1.356] (exact sign-flip *P* = 0.0312); over sequence-only, the 95% CI was [0.156, 0.540] (exact *P* = 0.0156). Conversely, shuffling local contacts across the 43 corners over 25 random seeds erased the gain over baseline *B* (−0.057 median bits; −0.103 mean bits).

Univariate contact contrasts explain why local packing succeeds when global confidence saturates (Figure 3D; Document S1, Table S5). Counting heavy-atom CDR3*β*–peptide contacts within 4.5 Å alone classified 46 of 48 tetrads (95.8%; 0.998 symmetrized AUROC). Preferred pairings gained a median signed tetrad contrast of +60.5 CDR3*β* contacts (mean +56.77), accompanied by denser nonpolar carbon–carbon packing (0.992 symmetrized AUROC). Preferred pairings also brought the nearer CDR3 loop closer to the central P4–P8 peptide bulge, where middle residues of a 9-mer arch out of the HLA groove. The signed minimum-distance contrast averaged −3.54 Å (median −0.86 Å). Total CDR3 contacts (+37.98 mean) trailed CDR3*β* contacts alone because preferred pairings formed slightly fewer contacts with the invariant CDR3*α* loop (Document S1, Table S5). However, yeast enrichment reflects multivalent cell-surface binding rather than 1:1 binding free energy. We therefore asked whether the same local descriptors predict energetic coupling between mutations in solution.

### Soluble thermodynamics and dynamics anchor energetics to buried short-range contacts

To anchor predicted structural contrasts to solution energetics, we examined three biophysical cohorts: soluble SPR double-mutant cycles in ATLAS, interface mutagenesis in SKEMPI-TCR, and explicit-solvent MD trajectories in DynaTPH. Using purified proteins, a four-corner SPR double-mutant cycle crosses wild-type and mutant receptors (*r*_0_, *r*_1_) with wild-type and mutant peptides (*p*_0_, *p*_1_), directly instantiating Corollary S1 in free-energy units. Under the convention that more negative Δ*G* denotes tighter binding, epistatic coupling equals ΔΔΔ*G* = *C*(Δ*G*) = Δ*G*_11_ + Δ*G*_00_ − Δ*G*_10_ − Δ*G*_01_, where negative ΔΔΔ*G* indicates synergistic coupling. Across four ATLAS [26] systems, we enumerated 29 double-mutant cycles. To avoid assay heterogeneity across studies, we focused on the largest single-study Biacore SPR series—13 A6 TCR–HLA-A*02:01 cycles [27]—and folded all 29 unique A6 corner complexes (Figure 4A–B; Table 2; Document S1, Table S8). Across these 29 folded A6 complexes, single-point substitutions shifted global ipTM by at most 0.02 relative to wild type. Predicting signed ΔΔΔ*G* by ridge regression with leave-one-cycle-out cross-validation (LOOCV), the full *B* ∪ *F* model reached a root-mean-square error (RMSE) of 0.731 kcal/mol (Pearson *r* = +0.157). That improved on baseline *B*, which gave 0.842 kcal/mol (*r* = −0.045). Yet *B* ∪ *F* beat simply predicting the mean of the remaining training cycles (0.764 kcal/mol) by only 0.033 kcal/mol, or 4.3%. Because the leave-one-out training mean (*S* − *y*_*i*_)*/*(*n* − 1) (with 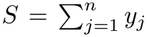 over outcomes *y*_1_, … , *y*_*n*_) automatically yields a correlation of *r* = −1.000 with *y*_*i*_, RMSE provides the appropriate benchmark. We also ran exploratory single-feature Spearman tests across the 25 features in *B* ∪ *F* that varied on A6 (four of 29 were constant). Signed ΔΔΔ*G* tracked contrasts in CDR3*α* pLDDT (*ρ* = −0.780, Benjamini–Hochberg *q* = 0.041) and lateral *V*-domain center-of-mass position along the pHLA groove (TCR CoM *y*; *ρ* = −0.725). For coupling magnitude |ΔΔΔ*G*|, tight < 3.8 Å CDR3*α* contact contrasts (|*C*(·)|; *ρ* = +0.638, *q* = 0.275) tracked coupling more strongly than the broader < 4.5 Å cutoff (*ρ* = +0.406; Document S1, Table S8). Thus, local geometry shows exploratory univariate links to point-mutation coupling, whereas multivariate LOOCV stays near the training mean across *n* = 13 cycles sharing one wild-type reference.

**Table 2:** Cross-tier synthesis of AlphaFold 3 specificity resolution from repertoire graphs to atomic coordinates. Global confidence separates coarse repertoire tetrads after baseline cancellation yet saturates on fixed-scaffold loop tetrads where sequence chemistry and local < 4.5 Å contacts drive discrimination; at single-point resolution, inter-seed contact turnover exceeds experimental crystal turnover. Abbreviations: add., additive; adj., adjusted; canon., canonical; sym., symmetrized; OOF, out-of-fold; LOO/LOOCV, leave-one-out / leave-one-cycle-out cross-validation; ON/OFF, template-enabled/template-ablated; WT/mut, wild-type/mutant; exp., experimental; seq-only, sequence-only; feat., feature; res., residue; sham, wild-type inter-seed control.

| Resolution Tier (Cohort) | Crossed Unit | Marginal / Global Baseline | Local < 4.5 Å / Intervention Readout | Key Finding |
|---|---|---|---|---|
| Tier 1a: Repertoire projection (Woods–Altin; IMMREP23) | *c*<sub>rank</sub> = *m* − *v* + *c* residual space | 36.5%–68.5% add. *R*<sup>2</sup> (both corpora); 48.7%–71.3% prefix×HLA (11.9%–50.8% adj.) | pDockQ2 AUROC 0.714 → 0.734, AP 0.436 → 0.373; MHC-matched AP 0.324 → 0.414; IEDB AP 0.138 → 0.068 | Mixed AUROC shifts; AP drops in 3 of 4 panels |
| Tier 1b: Same-HLA tetrads (IMMREP23) | 1,635 same-HLA 2 × 2 tetrads (549 corners) | ipTM 83.3% (0.907 sym.); pDockQ2 85.7% (0.911 canon. / 0.921 sym.); OOF 0.903 canon. / 0.913 sym. | +0.440 bits/tetrad over chance across 279 disjoint folds (*P* = 0.001) | Global interface quality separates decoys |
| Tier 2: Fixed-scaffold tetrads (Wang–Garcia B27) | 48 crossed tetrads (9 peps, 43 corners, *c*<sub>rank</sub>=29) | ipTM 0.490; 15-feat. *B* 0.802 (39/48); seq-only 1.000 (48/48) | Full *B* ∪ *F* 1.000 (48/48); Δ<sub>geom</sub>= + 0.661 vs. *B*; +0.358 bits vs. seq-only | Contacts sharpen log-score beyond sequence |
| Tier 3a: Soluble SPR cycles (ATLAS A6) | 13 single-study cycles (29 corners, 78 pairs) | LOO mean RMSE 0.764 (*r* = −1.000); *B* 0.842 kcal/mol (*r* = −0.045) | CDR3*α* pLDDT *ρ* = −0.780 (*q* = 0.041); LOOCV RMSE 0.731 (4.3% gain) | Exploratory univariate link; LOOCV near mean |
| Tier 3b: Energetics & MD (SKEMPI-TCR; DynaTPH) | 531 obs (458 uniq.); 58 cycles; 197 matched crystals | Surface \|ΔΔ*G*\| 0.091 kcal/mol; uncrossed MD–*K*<sub>*d*</sub> *ρ* = −0.069 (*c*<sub>rank</sub> = 1) | Core 0.944 kcal/mol (10.3×, cluster *P* = 2.21 × 10<sup>−6</sup>); crystal–MD *ρ* = +0.902 | Energetics concentrate in core burial sites |
| Tier 4: Atomic coordinates (TCR3d-Pre21 / Post21) | 22 ON/OFF pairs (15 single, 7 multi-res.) | Pre-cutoff ON WT→mut pep 0.098 Å (0.0% turnover) | Post-cutoff pep CDR3*β* 1.669 ON vs. 1.092 Å OFF; sham 58.3% vs. exp. 14.6% | Inter-seed turnover exceeds crystal shifts |

**Fig. 4:**
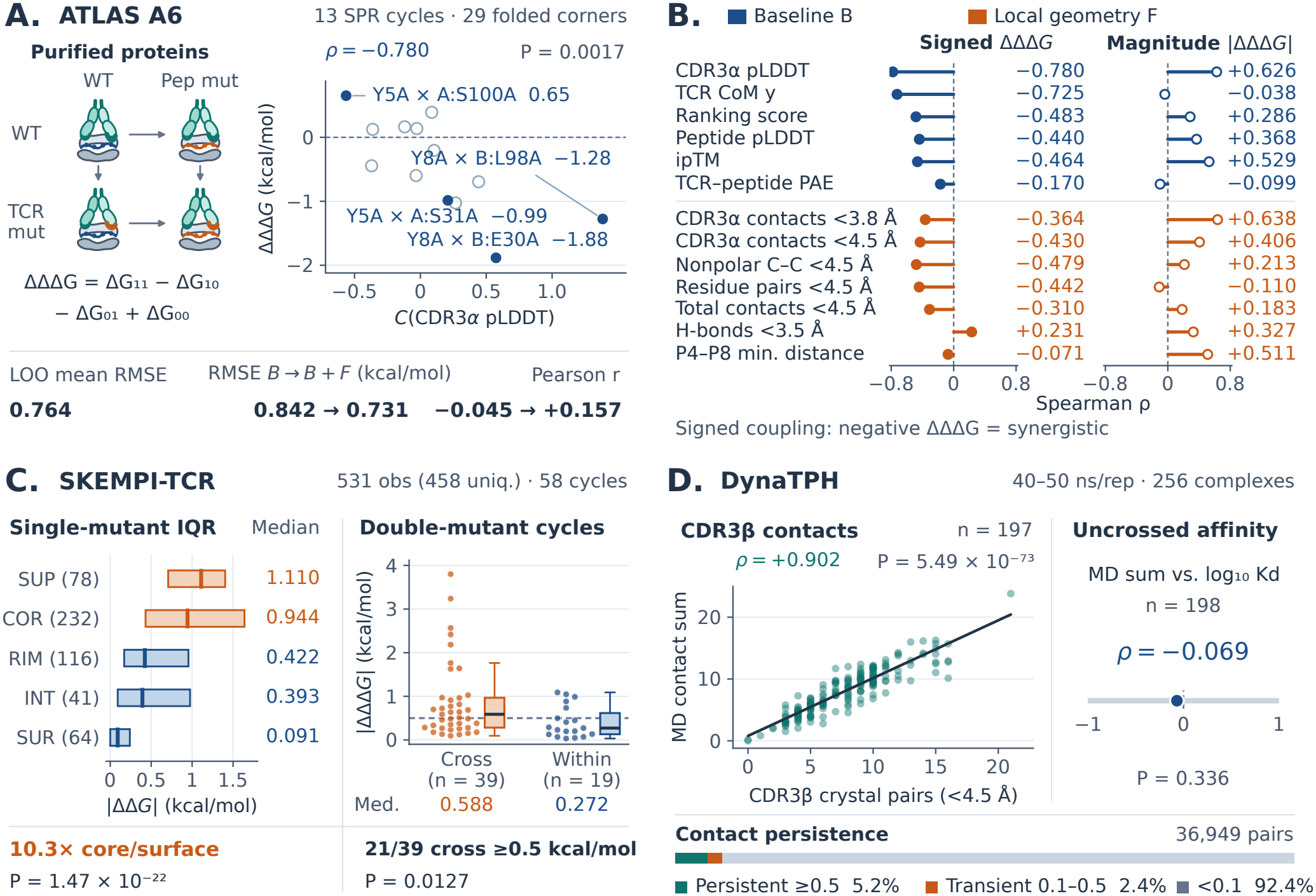
Soluble thermodynamic cycles, core burial mutagenesis, and all-atom dynamics localize energetics to short-range contacts. **A**. Soluble four-corner SPR cycle design (ΔΔΔ*G* = *C*(Δ*G*), where negative ΔΔΔ*G* denotes synergistic coupling) and signed coupling versus CDR3*α* pLDDT contrast across 13 ATLAS A6 cycles from a single study (29 folded corner complexes; 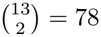 cycle pairs sharing the wild-type corner; *ρ* = −0.780, *P* = 0.0017, Benjamini–Hochberg *q* = 0.041 across 25 non-constant features). Inset compares LOOCV RMSE across the 13 cycles (*B* → *B* ∪ *F* : 0.842 → 0.731 kcal/mol; *r*: −0.045 → +0.157) against the leave-one-out training mean (0.764 kcal/mol; algebraic Pearson *r* = −1.000). **B**. Exploratory univariate Spearman correlations with signed ΔΔΔ*G* and |ΔΔΔ*G*| across baseline (*B*, including lateral variable-domain TCR CoM *y*) and local contact (*F*) features. **C**. SKEMPI-TCR single-mutant |ΔΔ*G*| distributions across 531 observations (458 unique PDB–mutation pairs): support (SUP, *n* = 78), core burial (COR, 232), rim (RIM, 116), interior (INT, 41), and surface controls (SUR, 64; one-sided Mann–Whitney *P* = 1.47 × 10^−22^ across observations; *P* = 2.21 × 10^−6^ across PDB medians for 28 core vs. 12 surface PDBs), paired with 58 double-mutation cycles comparing 39 cross-interface pairs (19 TCR–peptide, 20 TCR–MHC) against 19 same-side pairs (*P* = 0.0127). **D**. DynaTPH MD contact sums (three replicates of 40–50 ns per complex; 38.4 *µ*s cumulative) versus chain-matched CDR3*β* crystal residue pairs across 197 complexes with matched crystals (*ρ* = +0.902, *P* = 5.49 × 10^−73^), contrasted against uncrossed affinity correlation (*ρ* = −0.069, *P* = 0.336, *n* = 198). Across 36,949 residue pairs, 5.25% persisted (≥ 0.5 occupancy) and 2.37% were transient (0.1–0.5 occupancy), displayed rounded to 5.2% and 2.4%.

Independent experimental mutagenesis in SKEMPI-TCR confirms where binding energy concentrates across the interface (Figure 4C; Document S1, Table S6). Across 531 single-mutant observations (458 unique PDB–mutation pairs), buried core mutations at the binding interface shifted binding free energy by a median |ΔΔ*G*| of 0.944 kcal/mol. That shift was 10.3-fold larger than distant solvent-exposed surface controls at 0.091 kcal/mol (one-sided Mann–Whitney *P* = 1.47 × 10^−22^; *P* = 2.21 × 10^−6^ across medians of 28 core and 12 surface PDB structures). Across 58 double-mutation cycles in SKEMPI-TCR, 39 were cross-interface pairs (19 TCR–peptide and 20 TCR–MHC across human and murine alleles) and 19 were mutated on the same side. Cross-interface pairs showed more than twice the median coupling magnitude of same-side pairs (0.588 versus 0.272 kcal/mol, *P* = 0.0127). More than half of cross-interface pairs (21 of 39, or 54%) reached at least 0.5 kcal/mol of coupling.

Explicit-solvent molecular dynamics in DynaTPH next tested whether static crystal contacts reflect dynamic persistence and why uncrossed contact sums fail across unrelated scaffolds (Figure 4D; Document S1, Table S6). DynaTPH monitors 36,949 residue pairs across 256 complexes (simulation parameters in Figure 4D and Document S1, Table S6). Of these, 1,938 pairs (5.25%) persisted for at least half of each trajectory (≥ 0.5 occupancy), while 877 pairs (2.37%) formed transient contacts at 0.1–0.5 occupancy. Across 197 complexes with matched crystal structures, static < 4.5 Å crystal CDR3*β* contacts mirrored trajectory-summed MD contacts closely (*ρ* = +0.902, *P* = 5.49 × 10^−73^; pooled CDR3*α* + *β ρ* = +0.440). Yet across the 198 DynaTPH complexes with measured affinities, uncrossed MD contact sums showed virtually no correlation with the equilibrium dissociation constant log_10_ *K*_*d*_ (*ρ* = −0.069, *P* = 0.336, *n* = 198). Matched crystal contact sums similarly failed (*ρ* = −0.099 across the 179 complexes with both matched crystals and *K*_*d*_; Figure 4D). Consistent with Proposition S1, those 198 entries collapse to 195 unique receptor–pHLA pairs across 173 TCRs, 132 pHLAs, and 111 disconnected subgraphs (*c*_rank_ = 1, containing only one 2 × 2 tetrad). Without crossed comparisons, differences in scaffold compatibility, desolvation, and loop entropy across complexes remain uncanceled. Multivariate coupling error in A6 stayed near the training mean, and uncrossed contact sums failed across diverse DynaTPH scaffolds. We therefore moved to the atomic coordinate tier to compare experimental mutant displacements directly against AlphaFold 3’s own run-to-run variation.

### Multi-seed contact noise exceeds mutant crystal shifts alongside template sensitivity

At the atomic coordinate tier, we tested whether AlphaFold 3 predicts mutant structural remodeling above its own run-to-run dispersion and template sensitivity. From the TCR3d Class I catalog (Table 1), we selected 22 curated crystal pairs with verified < 4.5 Å CDR3–peptide contacts inside the crystallographic asymmetric unit. Auditing exact PDB release dates against AlphaFold 3’s September 30, 2021 training cutoff separated 3 pre-cutoff pairs (TCR3d-Pre21, 14%) from 19 post-cutoff pairs (TCR3d-Post21, 86%). By sequence edit distance, these 22 pairs comprise 15 single-residue substitutions (12 peptide, 3 TCR CDR3) and 7 multi-residue substitutions (4 peptide, 3 TCR CDR3). We folded each pair with identical multiple sequence alignments (MSAs) under two modes: with pre-cutoff PDB templates enabled versus with all protein structural templates cleared at inference (Figure 5; Document S1, Table S7). Before comparing coordinates, we superimposed all structures on the HLA *α*_1_*α*_2_ peptide-binding groove (Methods). To establish a run-to-run noise floor, we folded three wild-type reference complexes across three independent random seeds with templates cleared, giving nine dependent pairwise comparisons (three seed pairs per complex). Changing only the random seed shifted peptide backbones by a median of 0.306 Å, moved CDR3*β* loops by 0.738 Å, and turned over 58.3% of < 4.5 Å CDR3–peptide residue-pair contacts (Jaccard turnover). Across the 22 experimental crystal pairs, actual mutations moved peptide backbones by a median of 0.303 Å, with 11 of 22 pairs (50%) below the wild-type seed dispersion median. Actual mutations shifted CDR3*β* loops by a median of 0.426 Å and turned over 14.6% of contacts (Document S1, Table S7). Dispersion across repeated runs on identical wild-type sequences thus matches or exceeds median experimental mutant remodeling across these crystal pairs.

**Fig. 5:**
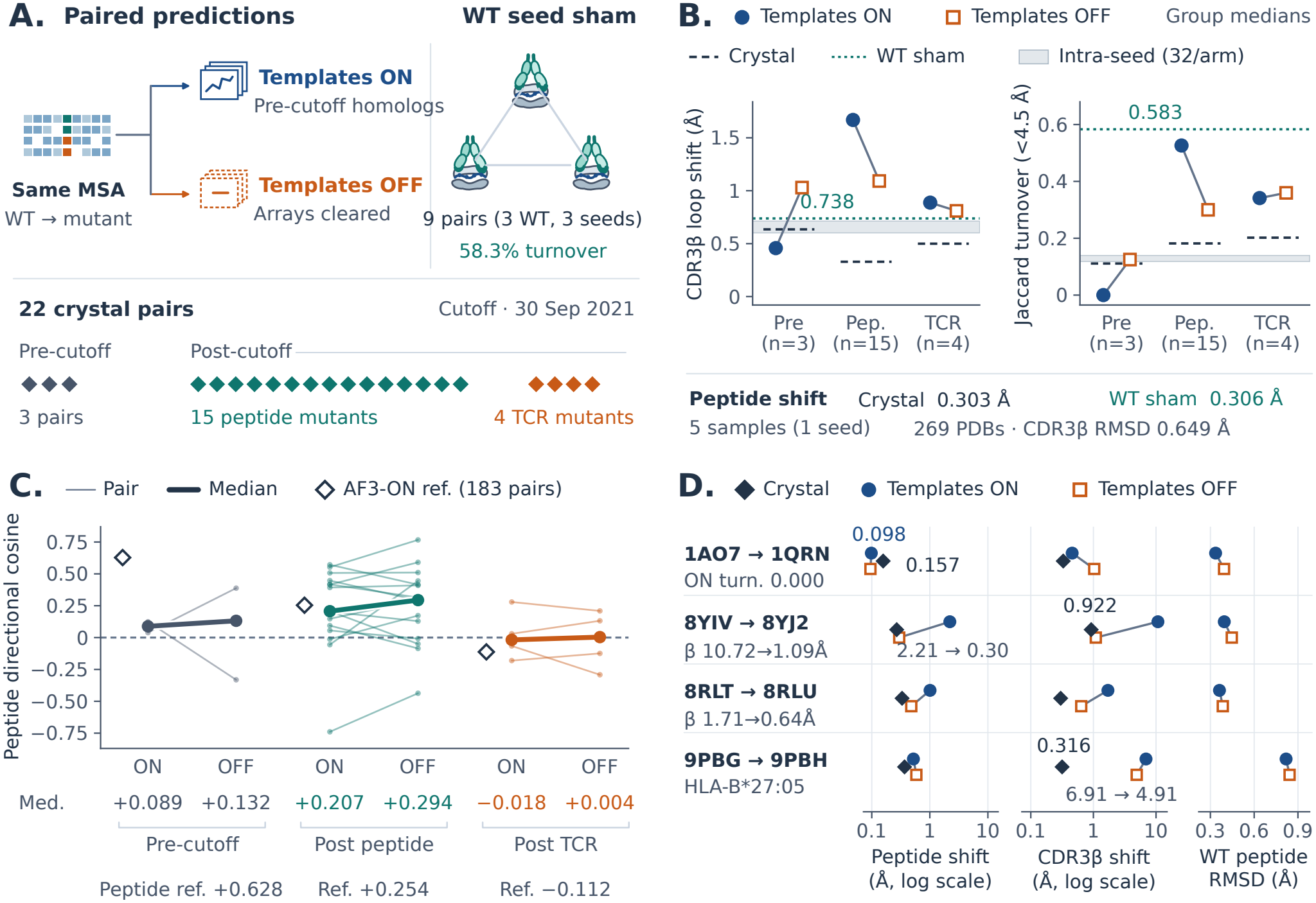
Wild-type seed dispersion exceeds mutant crystal shifts and exposes inference-time template artifacts. **A.** Paired design at fixed MSAs contrasting AlphaFold 3 predictions with templates enabled versus cleared across 22 crystal pairs audited by PDB release date (19 post-cutoff, 3 pre-cutoff; 15 single-residue and 7 multi-residue substitutions) and 9 pairwise wild-type (WT) multi-seed sham comparisons (3 WT complexes × 3 seeds, templates cleared). **B**. Stratum median CDR3*β* displacement (Å) and < 4.5 Å contact Jaccard turnover relative to experimental crystal medians, diffusion spread within a single seed across 32 complexes per arm (shaded band), the wild-type inter-seed floor (58.3% turnover; 0.738 Å), and the 269-PDB reference benchmark using one seed and five diffusion samples (CDR3*β* root-mean-square deviation, RMSD, 0.649 Å). **C**. Paired directional displacement cosines 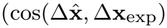 between predicted and experimental peptide displacement vectors) comparing template-enabled (ON) and template-ablated (OFF) predictions across all 22 pairs alongside the template-enabled reference distribution across 183 pairs (open diamonds). **D**. Exemplar pairs showing pre-cutoff template pinning (PDB 1AO7/1QRN), a post-cutoff template excursion reduced by ablation (PDB 8YIV/8YJ2), loop amplification (PDB 8RLT/8RLU), and HLA-B*27:05 mutant overshoot (PDB 9PBG/9PBH), together with predicted wild-type peptide RMSD.

Stratifying paired template-removal tests by PDB release date separated pre-cutoff template pinning from post-cutoff loop amplification (Figure 5B–D; Document S1, Table S7). On the three pre-cutoff pairs, enabling templates pinned predicted mutant remodeling near zero: 0.098 Å peptide shift, 0.458 Å CDR3*β* shift, and 0.0% contact turnover. Clearing templates increased predicted movement across all three readouts (0.167 Å peptide shift, 1.030 Å CDR3*β* shift, and 12.5% contact turnover). On 15 post-cutoff peptide mutant pairs, experimental crystals showed medians of 0.329 Å in CDR3*β* shift and 18.2% in contact turnover. Yet enabling pre-cutoff templates amplified median predicted CDR3*β* shifts from 1.092 to 1.669 Å and raised the fraction of contacts that change from 30.0% to 52.6%. Directional cosine similarity—the alignment between predicted and experimental peptide displacement vectors—remained low under both modes (+0.207 with templates versus +0.294 without). On four post-cutoff TCR mutant pairs, predicted peptide shifts overshot experimental displacements by a median ratio of 3.07 across pairs with templates and 2.43 without (ratios of stratum medians: 2.84 and 2.68). Directional cosines on these TCR mutants hovered near zero (−0.018 with templates and +0.004 without).

Exemplar pairs illustrate how templates distort post-cutoff predictions, including loop amplification (PDB 8RLT/8RLU) and template-driven loop jumps (Figure 5D). On a post-cutoff decamer mutant pair (PDB 8YIV/8YJ2), standard search matched peptide templates only to decamers, supplying four peptide templates (Methods). Clearing those four peptide templates cut predicted CDR3*β* movement from 10.719 to 1.092 Å (matching the 15-pair median) against 0.922 Å experimentally. Conversely, both modes still produced 4.91–6.91 Å loop jumps on an HLA-B*27:05 multi-residue mutant pair (PDB 9PBG/9PBH) whose crystal loop moved only 0.316 Å. Single-seed coordinate shifts comparable to this wild-type dispersion floor are therefore difficult to interpret alongside template sensitivity.

## Discussion

Viewing structural TCR prediction through crossed 2 × 2 comparisons changes how AlphaFold 3 benchmarks should be designed and interpreted. AlphaFold 3 performance varies markedly across the four regimes—repertoire, fixed-scaffold isogenic, soluble biophysical, and crystallographic—depending on which baseline layers can vary (Table 2). Whenever repertoire screens pair each cognate receptor with one epitope alongside computational decoys, positive-pair cycle rank collapses to zero. Across the full scored repertoire corpora, additive receptor folding competence (*a*_*r*_) and pHLA presentation stability (*b*_*p*_) absorb 36.5% to 68.5% of raw score variance. Projecting scores onto closed-loop cycle contrasts (Π_cyc_) removes (*a*_*r*_, *b*_*p*_) identically. Matching 2 × 2 tetrads on a single HLA allele further cancels constant docking offsets between the germline scaffold and the HLA allele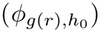.

Across the first two regimes, global confidence and local packing serve distinct roles. On coarse repertoire tetrads contrasting diverse TCRs against computational decoys inside shared HLA grooves [12], global interface quality (pDockQ2, pDockQ-AB, and ipTM) still separates cognate from decoy diagonals after removing marginal baselines. This result agrees with prior studies that adjust structural PAE scores for marginal offsets [8, 16]. Yet removing baseline offsets lowers average precision across IMMREP23 and Woods–Altin IEDB [10], showing why both AUROC and AP should be reported on cycle residuals. In the Wang–Garcia B27 yeast-display library [25], where HLA-B*27:05 and the germline scaffold are held constant and tetrads contrast experimentally measured opposing yeast-enrichment preferences rather than computational decoys, global ipTM performs at chance (0.490 symmetrized AUROC). In that fixed-scaffold regime, sequence chemistry already classifies all 48 tetrads. Adding the 14 predicted < 4.5 Å CDR3–peptide contact features produces sharper out-of-fold pairing probabilities over both baseline *B* (+0.661 bits) and sequence chemistry alone (+0.358 bits).

Biophysical benchmarks place these structural signals in physical context. In SKEMPI-TCR [28], buried core mutations shift binding free energy 10.3-fold more than surface controls, and cross-interface double mutants show more than twice the median coupling of same-side pairs. In DynaTPH [29], static crystal CDR3*β* contacts mirror MD contact totals across 197 structures. Yet uncrossed contact sums show virtually no correlation with equilibrium affinity on a structural collection with cycle rank *c*_rank_ = 1, where scaffold compatibility and desolvation baselines remain uncanceled. Across 13 soluble A6 SPR cycles compiled from ATLAS [26, 27], local geometry shows exploratory univariate correlation with coupling, but leave-one-cycle-out prediction error stays close to the training mean. Moving from solution energetics to atomic coordinates, paired template ablations across 22 TCR3d crystal pairs [30, 31] and multi-seed wild-type controls show how coordinate dispersion bounds small predicted shifts. These findings complement recent work showing that mutational ΔΔ*G* prioritization depends strongly on AlphaFold 3 structural scaffolds [20]. Specifically, contact turnover between independent seeds with templates cleared across three wild-type complexes (58.3%) exceeds median experimental turnover across 22 mutant crystal pairs (14.6%). Meanwhile, enabling templates pins pre-cutoff structures and amplifies post-cutoff CDR3*β* excursions.

Three benchmark practices follow directly. First, standardized TCR library assays such as T-RAP [11] and paired library screens such as PAIR-Scan [33] should assemble complete 2 × 2 tetrads rather than relying on positive cycle rank alone (which admits six-edge loops without tetrads). They should also report both AUROC and AP on cycle residuals. Second, engineering studies on a fixed HLA allele should benchmark models built on local < 4.5 Å contacts or multi-structure interface ensembles [19] directly against sequence-only baselines, resampling by motif block across crossed tetrads. Third, mutant coordinate analyses should audit PDB release dates and evaluate predicted shifts across multiple independent seeds both with and without templates. Integrating these crossed specificity benchmarks with upstream HLA-I presentation-state remodeling [34–36], conserved viral–self peptide-bulge geometry [37], and downstream clonal expansion across the T-cell repertoire [38] will connect molecular interface physics to human T-cell recognition.

Five empirical boundaries define the scope of these conclusions. First, additive cancellation holds on the declared score scale of Eq. (1), and the conditional logistic orientation odds in Corollary S1 assume binary pair outcomes that are conditionally independent given the receptor, peptide, and scaffold baselines. Second, repertoire negatives in the Woods–Altin panels [10] and IMMREP23 [4] are computationally constructed decoys, with pairing biases in the negative sets documented in IMMREP23 [4]. Third, all 48 folded Wang–Garcia B27 tetrads hold HLA-B*27:05 constant and share variant 19.2C5 across five motif clusters (six motif-pair fold blocks), so cross-fitted models test generalization to unseen peptide motifs within one receptor family. Furthermore, fourth-round yeast enrichment measures multivalent avidity rather than continuous solution kinetics, and the B27 T-cell activation panels cataloged for context in Table 1 (Document S1, Table S9) remain outside the folded subset. Fourth, all 13 folded A6 SPR cycles share one wild-type reference corner (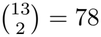 pairs of cycles sharing that corner) inside one crystal scaffold.

Fifth, our coordinate benchmarks evaluated one random seed with five diffusion samples across 22 pairs (alongside three independent seeds on three wild-type complexes) using AlphaFold 3 version 3.0.3 with fixed network weights. Because a single seed cannot estimate between-seed dispersion beyond our three wild-type references, full multi-seed ensembles and recalibration on future structure predictors remain open tasks.

## Methods

### Datasets and resources

This study analyzes public experimental and benchmark datasets alongside in silico predictions generated with AlphaFold 3 v3.0.3 [9] without new human or animal recruitment. Dataset selection followed pre-specified criteria (Document S1). At the repertoire and isogenic tiers, we analyzed benchmark graphs from the Woods–Altin cohorts [10] and IMMREP23 [4, 12], alongside isogenic HLA-B*27:05 TRAV21/TRBV9 yeast-display enrichment scans [25] and cataloged (not structurally modeled) T-cell activation panels [25, 32]. At the biophysical and crystallographic tiers, we analyzed four-corner SPR cycles on purified soluble proteins from a single A6 study [26, 27], single- and double-mutation affinity controls from SKEMPI-TCR [28], explicit-solvent MD trajectories from DynaTPH (three replicates of 40–50 ns per complex) [29], and Class I ternary crystal pairs from TCR3d [30, 31] audited by exact PDB release date relative to the September 30, 2021 AlphaFold 3 cutoff into TCR3d-Pre21 and TCR3d-Post21. In TCR3d, asymmetric units with no CDR3–peptide contacts within < 4.5 Å inside the unit were excluded algorithmically prior to coordinate comparison. All public cohorts, software packages, and versioned pipelines are cataloged in Table 3 and Document S1.

**Table 3:**
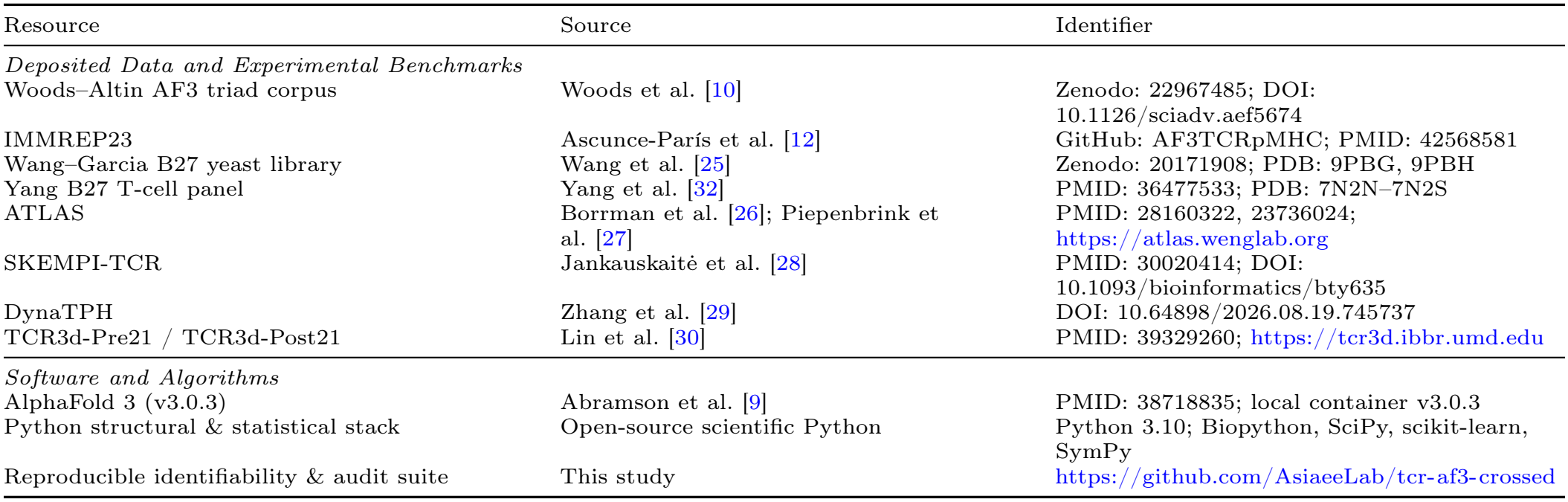
Public datasets, software environments, and analytical resources. Primary experimental benchmarks, structural cohorts, software packages, and repository identifiers used in this study.

| Resource | Source | Identifier |
|---|---|---|
| *Deposited Data and Experimental Benchmarks* |  |  |
| Woods–Altin AF3 triad corpus | Woods et al. [10] | Zenodo: 22967485; DOI: 10.1126/sciadv.aef5674 |
| IMMREP23 | Ascunce-París et al. [12] | GitHub: AF3TCRpMHC; PMID: 42568581 |
| Wang–Garcia B27 yeast library | Wang et al. [25] | Zenodo: 20171908; PDB: 9PBG, 9PBH |
| Yang B27 T-cell panel | Yang et al. [32] | PMID: 36477533; PDB: 7N2N–7N2S |
| ATLAS | Borrman et al. [26]; Piepenbrink et al. [27] | PMID: 28160322, 23736024; https://atlas.wenglab.org |
| SKEMPI-TCR | Jankauskaitė et al. [28] | PMID: 30020414; DOI: 10.1093/bioinformatics/bty635 |
| DynaTPH | Zhang et al. [29] | DOI: 10.64898/2026.08.19.745737 |
| TCR3d-Pre21 / TCR3d-Post21 | Lin et al. [30] | PMID: 39329260; https://tcr3d.ibbr.umd.edu |
| *Software and Algorithms* |  |  |
| AlphaFold 3 (v3.0.3) | Abramson et al. [9] | PMID: 38718835; local container v3.0.3 |
| Python structural & statistical stack | Open-source scientific Python | Python 3.10; Biopython, SciPy, scikit-learn, SymPy |
| Reproducible identifiability & audit suite | This study | https://github.com/AsiaeeLab/tcr-af3-crossed |

### Bipartite identifiability and orthogonal cycle projection

For any bipartite screen *G* = (*V*_*R*_, *V*_*P*_ , *E*) with edge incidence matrix *A* ∈ {0, 1}^*m*×*v*^, score vector *s* ∈ R^*m*^, and structural decomposition *s*_*rp*_ = *a*_*r*_ + *b*_*p*_ + *ϕ*_*g*(*r*),*h*(*p*)_ + *τ*_*rp*_, write 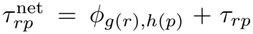 and *θ* = (*a, b*) ∈ R^*v*^ so *s* = *Aθ* + *τ*^net^. Two distinct non-identifiabilities arise: fitted additive parameters 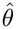 in 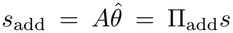 are determined only up to shifts that are constant within each connected component in ker(*A*), whereas arbitrary shifts *δ* ∈ R^*v*^ reallocate signal between additive and unrestricted interaction terms via (*θ* + *δ, τ* ^net^ − *Aδ*) without altering *s*. The orthogonal residual *s*_cyc_ = Π_cyc_*s* = *s*−*s*_add_ isolates the cycle subspace ker(*A*^⊤^) of dimension *c*_rank_(*G*) = *m*−*v* +*c* (Proposition S1; Document S1, Section S1). Exact projection matrices are built via singular value decomposition (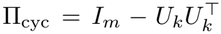, where *I*_*m*_ is the *m* × *m* identity matrix and *U*_*k*_ ∈ R^*m*×*k*^ holds the *k* = *v* − *c* left singular vectors of *A* with nonzero singular values), preserving exact rank on complete bipartite graphs *K*_2,2_ and *K*_5,4_, cycles of six edges (C_6_), and disconnected stars where unpivoted QR factorization on rank-deficient incidence matrices fails. Across IMMREP23, joint categorical regressions grouped each pair by the leading 75 amino acids of both TCR chains concatenated with the HLA allele 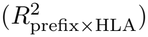, reporting in-sample *R*^2^, *R*^2^ adjusted for degrees of freedom, and cross-validated *R*^2^ leaving out one pair at a time across the 2,725 non-singleton pairs, alongside the (1,455−1)*/*(3,484−1) = 41.7% value expected under isotropic noise. On matched 2×2 tetrads (*r*_1_, *r*_2_)×(*p*_1_, *p*_2_) sharing fixed HLA allele 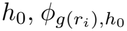 depends only on *r*_*i*_ and cancels alongside *a*_*r*_ and *b*_*p*_ under *C*(*X*) = *X*_11_ +*X*_22_ −*X*_12_ −*X*_21_. Under conditionally independent Bernoulli edges with marginal logits *s*_*rp*_, conditional orientation odds for *Z*_*t*_ ∈ {0, 1} follow logit Pr(*Z*_*t*_ = 1 | margins) = *C*(*τ*) (Corollary S1; Document S1, Table S1).

### AlphaFold 3 structural prediction and inference-time template ablation

All custom complexes were folded using local AlphaFold 3 v3.0.3 with one random seed and five diffusion samples per run, reusing identical MSAs per unique receptor, HLA, and *β*_2_-microglobulin chain. All 9-mer peptides carried zero templates under standard AlphaFold 3 search, whereas five decamer inputs folded with templates enabled (including PDB 8YIV and 8YJ2) carried four peptide templates each. For crystal mutant pairs, wild-type and mutant complexes were folded identically at fixed MSAs under two modes—with pre-cutoff PDB templates enabled and with all protein template arrays cleared at inference—alongside three independent seeds on three wild-type reference complexes (nine pairwise comparisons). For reference dispersion baselines (Figure 5B–C; Document S1, Table S7), we also evaluated diffusion spread within a single seed (samples 0 versus 1) across all 32 unique PDB complexes spanning the 22 pairs under each template mode. In addition, we evaluated the 269 precomputed Class I PDB AlphaFold 3 models (one seed and five diffusion samples, giving 2,690 pairwise comparisons) distributed in the Ascunce-París et al. repository [12], 265 of which entered their published training set for docking quality tiers. Those 269 models covered 183 TCR3d crystal mutant pairs with docked asymmetric units (151 peptide mutants and 32 TCR mutants), supplying a broader template-enabled reference distribution for directional cosines. Experimental and predicted chains were matched around the peptide and aligned via Kabsch superposition on HLA *α*_1_*α*_2_ residues 1–180 before computing peptide backbone shifts, directional cosine 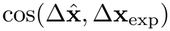 between predicted and experimental peptide displacement vectors, CDR3*α/β* loop displacement anchored on International ImMunoGeneTics (IMGT) numbering, and < 4.5 Å contact Jaccard turnover indexed over extracted CDR3 and peptide positions.

### Local interfacial contact geometry versus global confidence blocks

From each folded structure we extracted 15 baseline features (block *B*): global ipTM, ranking score, symmetrized TCR–peptide PAE normalized via 1*/*(1 + (PAE*/*10)^2^), peptide-to-TCR contact probability, peptide and CDR3*α/β* pLDDT, three Cartesian coordinates of the TCR variable-domain center of mass after pHLA alignment (CoM *x, y, z*), crossing and incident docking angles, and three CDR3*β*×peptide sequence chemistry products—the product of summed net charges at pH 7.4 and the products of mean per-residue Kyte–Doolittle hydrophobicity and molecular weight. We paired *B* with 14 local < 4.5 Å contact features (block *F*): heavy-atom CDR3*α/β*–peptide contacts within 4.5 Å and 3.8 Å, residue pairs within 4.5 Å, polar nitrogen–oxygen pairs representing hydrogen bonds within 3.5 Å, salt bridges within 4.0 Å, nonpolar carbon–carbon pairs within 4.5 Å, the contacted fraction of the central peptide bulge (P4–P8 for 9-mers; P4–P9 for decamers), the mean minimum distance per bulge residue to the nearer CDR3 loop, and indicators for empty interfaces. In IMMREP23, the nine decomposed confidence metrics comprise pDockQ2, pDockQ-AB across chains A and B, high-quality docking probability *P* (HQ), ipTM, maximum ipTM (ipTM-max), normalized interface predicted distance error (norm-ipDE), normalized interface PAE (norm-ipAE), and CDR3*α* and CDR3*β* pLDDT. Setting aside ipTM-max leaves eight non-collinear families for univariate ranking, while pairing mean and extreme diffusion-sample summaries (mean and minimum ipAE, mean and maximum ipTM) with the remaining six metrics yields ten summary features for the cross-fitted classifier.

### Quantification and statistical analysis

To measure paired out-of-fold log-score gain Δ_bits_(*ℳ*_1_, *ℳ*_0_) in bits per tetrad over held-out tetrads *t* ∈ T , we averaged the log-probability ratio 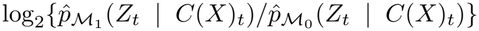 on the observed orientation *Z*_*t*_ ∈ {0, 1}, writing Δ_geom_ = Δ_bits_(*B* ∪ *F, B*) for the gain from adding local contacts *F* to baseline *B*. Each model *ℳ* uses zero-intercept (odd-symmetric) *L*_2_-regularized conditional logistic regression with penalty tuning inside each training fold, evaluated across folds disjoint by peptide motif in Wang–Garcia B27 and across 279 vertex-disjoint folds in IMMREP23 (excluding every training tetrad that shares a receptor or peptide vertex with the test fold). Canonical AUROC depends on orientation coding, so we report both canonical AUROC and a symmetrized AUROC invariant to label swaps, computed by concatenating (*C, Z*) with (−*C*, 1 − *Z*). In Wang–Garcia B27, the five peptide motif clusters form six observed unordered pairs of clusters (13, 13, 7, 7, 4, and 4 tetrads per block), yielding 2^6^ = 64 exact block sign-flip patterns. Primary inference resamples across these six motif-pair blocks (*N*_boot_ = 2,000 bootstraps; one-sided exact 2^6^ sign-flip *P* = 1*/*64 = 0.0156 versus sequence-only and *P* = 2*/*64 = 0.0312 versus *B*, agreeing with 2,000 Monte Carlo draws at *P* = 0.015 and 0.034). Alongside this primary block analysis, we ran sensitivity checks using two-way clustering by peptide and TCR variant (*N*_boot_ = 2,000, 10,000 permutations), peptide-disjoint folds and an AlphaFold 3-only baseline without sequence features (*N*_boot_ = 1,000, 5,000 permutations), and geometry shuffles across corners over 25 random seeds; IMMREP23 cross-fitted inference used *N*_boot_ = 500 bootstraps and 1,000 permutations (Document S1, Table S4). In A6 SPR cycles, prediction leaving out one cycle at a time used standardized ridge regression with inner cross-validation across nine log-spaced penalties (*α* ∈ [10^−1^, 10^3^]), and Benjamini–Hochberg *q*-values controlled the false discovery rate across all 25 non-constant features in *B* ∪ *F* . One-sided Mann–Whitney *U* tests evaluated pre-specified directional SKEMPI-TCR hypotheses at observation and PDB-cluster median levels, two-sided Wilcoxon signed-rank tests compared paired template modes (*n* ≥ 5), and Spearman correlations evaluated continuous thermodynamic couplings. Exact evaluated scope and provenance appear in Document S1.

## Data availability

All primary experimental benchmarks analyzed here are publicly deposited (Table 3), including the Woods–Altin AlphaFold 3 triad corpus (Zenodo: 22967485), IMMREP23, the Wang–Garcia B27 yeast-display library and activation panel (Zenodo: 20171908), Yang B27 T-cell measurements, ATLAS, SKEMPI-TCR, DynaTPH, and TCR3d-Pre21 and TCR3d-Post21 coordinates from the Protein Data Bank.

## Code availability

All standalone analysis scripts, derived verification tables, unit tests, and five interactive R Markdown walkthrough reports are publicly available at https://github.com/AsiaeeLab/tcr-af3-crossed.

## Acknowledgments

We thank the investigators behind the Woods–Altin, IMMREP23, T-RAP/PAIR-Scan, Wang–Garcia, Yang, ATLAS, SKEMPI-TCR, DynaTPH, and TCR3d resources for open data release. Elements of this paper were supported by National Institutes of Health grants P50GM115305, R01HG010863, R01AI152183, R21AI139021, U01AI154659, and U54AI205728, and by institutional funds from the Department of Biostatistics, Vanderbilt University Medical Center. E.J.P. receives current primary funding from R21AI139021, U54AI205728, and the LEO Foundation.

## Author contributions

A.A. conceived the crossed 2 × 2 benchmarking framework, developed the statistical methodology, performed the AlphaFold 3 modeling and quantitative analyses, and drafted the manuscript. K.H. contributed AlphaFold 3 modeling expertise, structural workflow setup, and interpretation of predicted complex geometry. D.A.O. advised on AlphaFold 3 deployment and three-dimensional structural modeling, guided structural interpretation of TCR–pHLA interfaces, and co-supervised the study. S.A.M. and E.J.P. contributed T-cell immunology, HLA restriction, and peptide-recognition expertise, guided biological framing, and critically revised the manuscript. All authors reviewed and approved the final manuscript.

