## Supplementary Document S1 for "Structural resolution of T-cell receptor specificity in AlphaFold 3 predictions"

### Supplemental Information (Document S1)
### Structural resolution of T-cell receptor specificity in AlphaFold 3 predictions


Amir Asiaee[1,*], Kuniko Hunter[2], Simon A. Mallal[3,4], Elizabeth J. Phillips[3,4], and David A. Ostrov[5,*]

[1]Department of Biostatistics, Vanderbilt University Medical Center, Nashville, TN 37232, USA
[2]Division of Clinical Pharmacology, Department of Medicine, Vanderbilt University Medical Center, Nashville, TN 37232, USA
[3]Department of Medicine, Vanderbilt University Medical Center, Nashville, TN 37232, USA
[4]Institute for Immunology and Infectious Diseases, Murdoch University, Perth, WA 6150, Australia
[5]Department of Pathology, Immunology and Laboratory Medicine, University of Florida College of Medicine, Gainesville, FL 32610, USA
[*]Co-corresponding authors: amir.asiaeetaheri@vumc.org (A.A.), ostroda@pathology.ufl.edu (D.A.O.)


#### S1 Formal Identifiability Proofs and Unified Notation

Let $G = (V_R, V_P, E)$ be an undirected bipartite assay graph connecting receptor nodes $V_R$ ($|V_R| = n_R$) and peptide–HLA ligand nodes $V_P$ ($|V_P| = n_P$). The graph has $v = n_R + n_P$ total vertices, $m = |E|$ evaluated pairs, and $c$ connected components. Denote the germline $V$-domain of receptor $r \in V_R$ by $g(r)$ and the HLA allele of ligand $p \in V_P$ by $h(p)$. On a declared score scale, consider the four-component structural decomposition on edges $e = (r, p) \in E$:

$$s_{rp} = a_r + b_p + \phi_{g(r),\,h(p)} + \tau_{rp}, \tag{1}$$

where $a_r \in \mathbb{R}$ captures additive receptor folding competence or framework affinity; $b_p \in \mathbb{R}$ captures additive pHLA presentation stability or assay sensitivity; $\phi_{g(r),\,h(p)} \in \mathbb{R}$ captures germline-by-HLA scaffold docking compatibility; and $\tau_{rp} \in \mathbb{R}$ is the partner-specific pairing interaction. On a general multi-HLA graph, write $\tau_{rp}^{\text{net}} = \phi_{g(r),\,h(p)} + \tau_{rp}$ for the combined non-additive term. Let $A \in \{0, 1\}^{m \times v}$ be the edge–vertex incidence matrix of $G$ whose $(r, p)$ row places $+1$ in column $r$ and $+1$ in column $n_R + p$, and stack $\theta = (a, b) \in \mathbb{R}^v$ and $s = A\theta + \tau^{\text{net}} \in \mathbb{R}^m$.

**Proposition S1** (Bipartite Score-Contrast Identifiability and Cycle-Rank Theorem)**.** *Under the structural parameterization* (1) *on a declared score scale, motivated by two-way fixed-effect network models [1]:*

1. *The column rank of the main-effects incidence matrix $A$ equals $\operatorname{rank}(A) = k = v - c$, and the dimension of the orthogonal cycle-contrast subspace $\ker(A^\top) \subset \mathbb{R}^m$ equals the graph cycle rank (first Betti number)*

   $$c_{\text{rank}}(G) = m - v + c. \tag{2}$$

   *On any acyclic forest or union of one-ligand-per-TCR stars ($m = v - c$), $c_{\text{rank}}(G) = 0$ and $\ker(A^\top) = \{0\}$, so any interaction vector $\tau^{\text{net}} \in \mathbb{R}^m$ is absorbed by marginal effects $(a_r, b_p)$ and projection onto $\ker(A^\top)$ annihilates the score vector identically.*

2. *Two distinct parameter ambiguities govern* (1)*: for fixed $A\theta$, the additive parameters $\theta$ are identified only up to component-constant shifts in $\ker(A)$ ($\dim \ker(A) = c$), whereas reallocating any arbitrary*

*vector $\delta \in \mathbb{R}^v$ via $(\theta + \delta, \tau^{\text{net}} - A\delta)$ leaves $s = A\theta + \tau^{\text{net}}$ unchanged, so $\tau^{\text{net}}$ is identifiable only up to $\text{col}(A)$ unless a gauge constraint such as $A^\top \tau^{\text{net}} = 0$ is imposed. Letting $A = U\Sigma W^\top$ denote the singular-value decomposition with $k = v - c$ nonzero singular values and leading left singular matrix $U_k \in \mathbb{R}^{m \times k}$, the exact orthogonal projectors onto $\text{col}(A)$ and $\ker(A^\top)$ are $\Pi_{\text{add}} = U_k U_k^\top$ and $\Pi_{\text{cyc}} = I_m - U_k U_k^\top$, respectively. The uniquely identifiable residual component is $\Pi_{\text{cyc}} s = \Pi_{\text{cyc}} \tau^{\text{net}}$, and every cycle contrast vector $u \in \ker(A^\top)$ satisfies $C_u(s) = u^\top s = u^\top \tau^{\text{net}}$.*

*Proof.* Construct the signed incidence matrix $\tilde{A}$ by multiplying the ligand columns $n_R + 1, \ldots, v$ by $-1$. Because each edge connects one receptor vertex and one ligand vertex, $\tilde{A}$ is the oriented incidence matrix of $G$, whose column rank is $k = v - c$. Negating columns preserves column rank, so $\text{rank}(A) = \text{rank}(\tilde{A}) = v - c$. By the rank–nullity theorem applied to $A^\top : \mathbb{R}^m \to \mathbb{R}^v$, $\dim \ker(A^\top) = m - \text{rank}(A^\top) = m - v + c = c_{\text{rank}}(G)$. When $G$ is an acyclic forest, every connected component $j \in \{1, \ldots, c\}$ has $m_j = v_j - 1$ edges, summing to $m = v - c$, hence $\dim \ker(A^\top) = 0$. Finally, for any $\delta \in \mathbb{R}^v$, $A(\theta + \delta) + (\tau^{\text{net}} - A\delta) = A\theta + \tau^{\text{net}}$; for any $u \in \ker(A^\top)$, $A^\top u = 0$ implies $u^\top (A\theta) = 0$ for all $\theta \in \mathbb{R}^v$, so $\Pi_{\text{cyc}} A\theta = 0$ and $u^\top s = u^\top \tau^{\text{net}}$. Under the orthogonal gauge $A^\top \tau^{\text{net}} = 0$, $\Pi_{\text{cyc}} \tau^{\text{net}} = \tau^{\text{net}}$. $\square$

Two algebraic distinctions govern empirical interpretation. First, $c_{\text{rank}}(G) = m - v + c$ is the linear dimension of the residual contrast space on $G$ rather than a count of independent biological replicates. A six-edge even cycle ($\mathcal{C}_6$) has $c_{\text{rank}} = 1$ with zero $2 \times 2$ tetrads, whereas many enumerated $2 \times 2$ tetrads can reuse a smaller set of corners and satisfy exact linear dependencies. Second, additive cancellation is scale-specific: effects that are additive on one score scale need not remain additive after a nonlinear monotone transformation, and holding HLA fixed cancels $\phi_{g(r),h_0}$ only when it remains constant across the compared peptides for each receptor.

**Corollary S1** (Matched $2 \times 2$ Tetrad Cancellation and Conditional Logistic Likelihood)**.** *On any matched $2 \times 2$ cycle $(r_1, r_2) \times (p_1, p_2)$ sharing a fixed HLA allele $h(p_1) = h(p_2) = h_0$, the germline-by-HLA terms $\phi_{g(r_1),h_0}$ and $\phi_{g(r_2),h_0}$ depend only on the receptor index and merge into $\tilde{a}_{r_i} = a_{r_i} + \phi_{g(r_i),h_0}$. Writing $s_{ij} = s_{r_i p_j}$ and $\tau_{ij} = \tau_{r_i p_j}$ for $i, j \in \{1, 2\}$, the tetrad contrast operator*

$$C(s) = s_{11} + s_{22} - s_{12} - s_{21} \tag{3}$$

*satisfies $C(s) = \tau_{11} + \tau_{22} - \tau_{12} - \tau_{21} = C(\tau)$, identically canceling $a_{r_1}, a_{r_2}, b_{p_1}, b_{p_2}, \phi_{g(r_1),h_0}$, and $\phi_{g(r_2),h_0}$ on the declared score scale. Following two-way conditional logit and tetrad-logit network formulations [1, 2], assume the four binary outcomes $Y_{ij} \in \{0, 1\}$ for $(i, j) \in \{1, 2\} \times \{1, 2\}$ are conditionally independent Bernoulli random variables with marginal logits $\text{logit} \Pr(Y_{ij} = 1) = s_{ij}$. Conditioned on the fixed discordant margins $(Y_{11} + Y_{12} = 1,\ Y_{21} + Y_{22} = 1,\ Y_{11} + Y_{21} = 1,\ Y_{12} + Y_{22} = 1)$, only two $2 \times 2$ tables remain admissible: the diagonal state $Z_t = 1$ ($Y_{11} = Y_{22} = 1, Y_{12} = Y_{21} = 0$) and the anti-diagonal state $Z_t = 0$ ($Y_{12} = Y_{21} = 1, Y_{11} = Y_{22} = 0$). Multiplying the four conditionally independent Bernoulli likelihoods yields conditional log-odds equal to $C(\tau)$:*

$$\Pr(Z_t = 1 \mid \textit{margins}) = \frac{\exp(s_{11} + s_{22})}{\exp(s_{11} + s_{22}) + \exp(s_{12} + s_{21})} = \text{logit}^{-1}\{C(\tau)\}. \tag{4}$$

In cross-fitted evaluation over held-out tetrads $t \in \mathcal{T}$, the log-score gain $\Delta_{\text{bits}}(\mathcal{M}_1, \mathcal{M}_0)$ (bits per tetrad) measures the mean held-out log-probability ratio on the observed orientation $Z_t \in \{0, 1\}$:

$$\Delta_{\text{bits}}(\mathcal{M}_1, \mathcal{M}_0) = \frac{1}{|\mathcal{T}|} \sum_{t \in \mathcal{T}} \log_2 \frac{\hat{p}_{\mathcal{M}_1}^{\text{OOF}}(Z_t \mid C(X)_t)}{\hat{p}_{\mathcal{M}_0}^{\text{OOF}}(Z_t \mid C(X)_t)}, \tag{5}$$

where $\hat{p}_{\mathcal{M}}$ comes from an odd-symmetric conditional logistic model fitted on feature set $\mathcal{M}$; we reserve $\Delta_{\text{geom}} = \Delta_{\text{bits}}(B \cup F, B)$ for the isolated gain of adding local contacts $F$ to baseline $B$. In soluble thermodynamic double-mutant cycles $(r_0, r_1) \times (p_0, p_1)$ with 0 denoting wild-type and 1 denoting mutant, the same $2 \times 2$ operator gives epistatic coupling $\Delta\Delta\Delta G = C(\Delta G) = \Delta G_{11} + \Delta G_{00} - \Delta G_{10} - \Delta G_{01} = C(\tau)$. Both Proposition S1 and Corollary S1 were verified symbolically with SymPy and numerically via SVD left-nullspace projection in our automated test suite across complete bipartite graphs $\mathcal{K}_{2,2}$ ($\text{rank} = 3, \text{tr}(\Pi_{\text{cyc}}) = 1$) and $\mathcal{K}_{5,4}$ ($\text{rank} = 8, \text{tr} = 12$), six-edge cycles $\mathcal{C}_6$ ($\text{rank} = 5, \text{tr} = 1$), and disconnected stars ($\text{tr} = 0$), agreeing with production least-squares residuals to $< 1.2 \times 10^{-15}$. Table S1 summarizes the unified notation across all four evaluation tiers.

Table S1: **Unified notation across the four structural resolution tiers.** Lowercase $c$ denotes connected components (matching Figure 1B), calligraphic $\mathcal{K}_{2,2}, \mathcal{C}_6$ denote graph families, $C(\cdot)$ denotes the $2 \times 2$ contrast operator, $g(r)$ denotes the germline $V$-domain, $h(p)$ is reserved exclusively for HLA alleles, $\delta \in \mathbb{R}^v$ denotes the reallocation vector, $k = v - c$ denotes incidence rank, $\Pi_{\text{add}}, \Pi_{\text{cyc}}$ denote SVD projectors, $X$ denotes feature blocks $(B, F)$, and $\mathbf{x}$ denotes 3D atomic coordinates.

| Symbol | Meaning | Tier 1: Repertoire | Tier 2: Isogenic | Tier 3: Soluble | Tier 4: Crystal |
| --- | --- | --- | --- | --- | --- |
| $V_R$, $V_P$ | Receptor & pHLA nodes | Benchmark TCRs & pHLAs | 6 CDR3$\beta$ variants on B*27:05 | A6 WT/mutants & peptides | WT/mutant crystal pairs |
| $m$, $v$, $c$ | Edges, vertices, components | 1,433–199,960 edges | 53 folded (43 used) corners | 29 folded corner complexes | 22 paired complexes |
| $s_{rp}$ | Score on declared scale | pDockQ2, ipTM, $-$ipAE, … | AF3/pose ($B$) + local ($F$) | Binding free energy $\Delta G$ | — |
| $a_r$, $b_p$ | Receptor & pHLA offsets | 36.5%–68.5% raw $R^2$ | Canceled by $C(\cdot)$ | Canceled by $C(\Delta G)$ | WT scaffold baseline |
| $\phi_{g(r),h(p)}$ | Germline $V \times$ HLA offset | Varies across HLAs | Constant (B*27:05, TRAV21) | Constant (A6/HLA-A*02) | Constant within pair |
| $\tau_{rp}$ | Edge pairing interaction | Target edge estimand | Target edge estimand | Edge energy interaction | — |
| $c_{\text{rank}}(G)$ | Cycle rank ($m - v + c$) | 1,221–189,823 (cognate 0–430) | 29 on 43-corner graph (48 tetrads) | 13 A6 cycles (DynaTPH: 1) | Paired ablation (rank 0) |
| $C(\cdot)$ | $2 \times 2$ contrast operator | 1,635 same-HLA tetrads | 48 fixed-HLA swaps | $\Delta\Delta\Delta G = C(\Delta G) = C(\tau)$ | — |
| $Z_t \in \{0, 1\}$ | Diagonal orientation label | Cognate diagonal | Yeast swap preference | — (continuous regression) | — |
| $\Delta_{\text{bits}}$ | OOF log-score gain (bits) | +0.440 vs. chance | +0.661 vs. $B$; +0.358 vs. seq. | — (LOOCV RMSE, $n = 13$) | — |
| $\Delta\hat{\mathbf{x}}$, $\Delta\mathbf{x}_{\text{exp}}$ | 3D coordinate displacement | — | — | — | Peptide/CDR3$\beta$ RMSD, cos |

#### S2 Data Sources, Resampling Counts, and Software Stack

All primary datasets, derived verification tables, and standalone analysis scripts accompany the review package:

- **Woods–Altin AlphaFold 3 triad corpus:** Zenodo record 22967485, comprising the cross-reactive TCR benchmark (CRESTA; 1,433 pairs), the MHC-matched panel (1,620 pairs), and the Immune Epitope Database (IEDB) repertoire table (199,960 rows across 20 columns, 9,307 cognate, zero missingness) [3].

- **IMMREP23 structural panel:** Ascunce-París et al. [4] benchmark repository, supplying per-model confidence summaries across 3,484 receptor–pHLA pairs (17,420 predicted models, one seed and five diffusion samples per pair across 6 HLA-I alleles) and 269 precomputed Class I PDB AlphaFold 3 complexes distributed in the repository (265 of which entered the published quality-tier training set).

- **Wang–Garcia B27 yeast-display library and T-cell panel:** Zenodo record 20171908 [5], comprising six per-variant round-4 enrichment tables (variants 19.2 and 19.2C1 through 19.2C5), the variant reference table, the activation binary matrix, and CDR3$\beta$ annotations, paired with quantitative CD69 measurements from Yang et al. [6]. From 1,676 discordant library tetrads spanning 181 peptides, folding 53 corners covering 10 peptides produced 48 tetrads with opposite binding preferences across 9 participating peptides, 43 distinct corners (cycle rank $43 - 15 + 1 = 29$), and 5 peptide motif clusters (6 observed unordered pairs of clusters forming fold blocks of 13, 13, 7, 7, 4, and 4 tetrads), with variant 19.2C5 shared across all 48 tetrads (12, 12, 10, 8, and 6 tetrads across the five partner variants).

- **ATLAS, SKEMPI-TCR, and DynaTPH:** Experimental mutant thermodynamic tables from ATLAS [7] (4 systems totaling 29 enumerated cycles), curated TCR–pMHC binding energy perturbations from SKEMPI 2.0 [8] (531 single-mutant observations across 458 unique PDB–mutation pairs and 58 double-mutation cycles), and explicit-solvent trajectory contact frequencies alongside the companion ATLAS-derived affinity table distributed in the DynaTPH repository [9, 7] (36,949 monitored residue pairs across 256 complexes; three 40–50 ns replicates per complex, 38.4 $\mu$s cumulative; 198 affinity-bearing complexes spanning 195 unique receptor–pHLA edges, 173 TCRs, 132 pHLAs, and 111 components, giving $c_{\text{rank}} = 1$). The 13 folded A6 cycles (29 corner complexes) derive from one single-study Biacore SPR series (PMID 23736024, 298.15 K) [10], excluding an indexed ATLAS typo entry (record 347) and matching constructs within peptide sequence, TCR substitution, and study.

- **TCR3d 2.0 and Protein Data Bank coordinate archive:** Curated TCR complex metadata from TCR3d 2.0 [11] (317 Class I catalog entries) alongside 322 archived experimental PDB coordinate files (321 matched in TCR3d: 249 Class I and 72 Class II, plus reference PDB 3D3V). All 22 paired ON/OFF crystal pairs were audited by exact PDB release date relative to September 30, 2021 (19 both post-cutoff, 3 pre-cutoff) and exact sequence edit distance (15 single-residue substitutions [12 peptide, 3 TCR CDR3] and 7 multi-residue substitutions [4 peptide, 3 TCR CDR3]). For directional cosine context (Main Text Figure 5C), 183 TCR3d crystal mutant pairs with docked asymmetric units (151 peptide mutants and 32 TCR mutants) covered by the 269 precomputed template-enabled Class I PDB models from the Ascunce-París et al. repository [4] supplied the broader template-enabled reference distribution.

- **Resampling and software stack:** Primary Wang–Garcia uncertainty resamples across the 6 observed fold blocks formed by peptide motif pairs ($N_{\text{boot}} = 2{,}000$ bootstraps; exact one-sided $2^6 = 64$ sign-flip enumeration yielding $P = 1/64 = 0.0156$ vs. sequence-only and $P = 2/64 = 0.0312$ vs. $B$, agreeing with 2,000 Monte Carlo draws at $P = 0.015$ and 0.034), accompanied by two-way cluster sensitivities at ($N_{\text{boot}} = 2{,}000$, 10,000 permutations), secondary sensitivities at (1,000, 5,000), IMMREP23 1,635-tetrad cross-fitting at ($N_{\text{boot}} = 500$, 1,000 permutations), and geometry shuffles across corners over 25 random seeds. Analyses ran under Python 3.10.12 (NumPy 1.26.4, pandas 1.5.3, SciPy 1.15.3, scikit-learn 1.6.1, SymPy 1.14.0, Biopython 1.88).

### S3 Supplemental Tables and Structural Control Audits

Table S2: **Additive variance decomposition, categorical prefix-by-HLA $R^2$, and cycle-residual discrimination across Woods–Altin and IMMREP23.** Joint additive fits regress scores onto $A\theta$; $R^2_{\text{TCR}}$ and $R^2_{\text{pMHC}}$ are non-orthogonal single-side fits. For IMMREP23 ($n = 3{,}484$), $R^2_{\text{prefix}\times\text{HLA}}$ reports the joint 1,455-group categorical fit (leading 75 residues of each TCR chain plus HLA allele; 759 singletons; expected $R^2 = 41.7\%$ under isotropic noise), alongside $R^2_{\text{adj}}$ adjusted for degrees of freedom and non-singleton out-of-fold $R^2_{\text{OOF}}$ ($n = 2{,}725$). Both AUROC and average precision (AP) are shown before and after cycle residualization.

| Cohort / Metric | $R^2_{\text{add}}$ | $R^2_{\text{TCR}}$ | $R^2_{\text{pMHC}}$ | $R^2_{\text{prefix}\times\text{HLA}}$ | $R^2_{\text{adj}}$ | $R^2_{\text{OOF}}$ | $\text{AUC}_{\text{raw}\to\text{cyc}}$ | $\text{AP}_{\text{raw}\to\text{cyc}}$ |
|---|---|---|---|---|---|---|---|---|
| Woods–Altin CRESTA (neg. ipAE) | 43.1% | 18.2% | 25.1% | — | — | — | $0.764 \to 0.777$ | $0.491 \to 0.463$ |
| Woods–Altin CRESTA (ipTM) | 36.5% | — | — | — | — | — | $0.732 \to 0.748$ | — |
| Woods–Altin MHC-match (neg. ipAE) | 45.8% | 24.8% | 23.7% | — | — | — | $0.743 \to 0.768$ | $0.324 \to 0.414$ |
| Woods–Altin IEDB (neg. ipAE) | 42.0% | 32.2% | 12.8% | — | — | — | $0.640 \to 0.618$ | $0.138 \to 0.068$ |
| IMMREP23 pDockQ2 | 43.9% | 40.8% | 5.3% | 59.4% | 30.4% | 15.4% | $0.714 \to 0.734$ | $0.436 \to 0.373$ |
| IMMREP23 pDockQ-AB | 53.8% | 48.1% | 9.7% | 65.5% | 40.8% | 28.7% | $0.699 \to 0.712$ | $0.430 \to 0.350$ |
| IMMREP23 $P(\text{HQ})$ | 44.0% | 42.0% | 3.1% | 48.7% | 11.9% | −0.4% | $0.680 \to 0.697$ | $0.434 \to 0.382$ |
| IMMREP23 ipTM | 47.0% | 43.0% | 6.0% | 67.2% | 43.7% | 25.4% | $0.718 \to 0.695$ | $0.447 \to 0.304$ |
| IMMREP23 ipTM-max | 46.8% | 42.8% | 5.9% | 66.7% | 42.9% | 23.9% | $0.717 \to 0.689$ | $0.445 \to 0.297$ |
| IMMREP23 norm-ipDE | 48.1% | 43.4% | 6.7% | 67.2% | 43.6% | 26.4% | $0.720 \to 0.702$ | $0.438 \to 0.318$ |
| IMMREP23 norm-ipAE | 47.4% | 42.6% | 7.2% | 66.6% | 42.6% | 25.0% | $0.715 \to 0.697$ | $0.430 \to 0.304$ |
| IMMREP23 CDR3$\alpha$ pLDDT | 68.5% | 67.0% | 2.4% | 68.7% | 46.2% | 31.1% | $0.661 \to 0.695$ | $0.377 \to 0.317$ |
| IMMREP23 CDR3$\beta$ pLDDT | 68.3% | 66.8% | 2.6% | 71.3% | 50.8% | 35.5% | $0.665 \to 0.703$ | $0.395 \to 0.325$ |

Table S3: **Same-HLA $2 \times 2$ crossed tetrad accuracy and out-of-sample cross-fitting in IMMREP23 ($n = 1{,}635$ tetrads reusing 549 distinct corners across 279 unique vertex-disjoint folds).** Univariate rankings cover the eight non-collinear confidence metric families (omitting ipTM-max). Fold-disjointness auditing confirmed zero receptor, peptide, or corner overlap between training and test sets. The 10-feature out-of-fold classifier spanning these eight families (mean/min ipAE, mean/max ipTM, and six single-summary metrics) achieved canonical AUROC 0.903, orientation-invariant symmetrized AUROC 0.913, accuracy 84.2%, and $\Delta_{\text{bits}} = +0.440$ bits/tetrad above chance (95% CI $[0.357, 0.515]$, $N_{\text{boot}} = 500$, $P = 0.001$).

| Score Metric (higher = better cognate) | Signed Mean | Tetrad Acc. | Canon. AUROC | Sym. AUROC |
|---|---|---|---|---|
| pDockQ2 | 0.365 | 85.7% | 0.911 | 0.921 |
| pDockQ-AB (chains A/B) | 0.181 | 85.2% | 0.917 | 0.925 |
| High-quality docking probability ($P(\text{HQ})$) | 0.082 | 84.7% | 0.903 | 0.904 |
| CDR3$\beta$ pLDDT | 8.894 | 84.4% | 0.909 | 0.920 |
| norm-ipDE | 0.312 | 83.8% | 0.903 | 0.917 |
| ipTM | 0.263 | 83.3% | 0.889 | 0.907 |
| CDR3$\alpha$ pLDDT | 7.956 | 82.7% | 0.891 | 0.895 |
| norm-ipAE | 0.345 | 82.3% | 0.884 | 0.901 |

Table S4: **Isogenic HLA-B*27:05 $2 \times 2$ crossed comparative log-score models in Wang–Garcia B27 ($n = 48$ folded tetrads from 1,676 library tetrads; 9 participating peptides, 43 corners, cycle rank 29, 5 motif clusters forming 6 unique motif-pair fold blocks).** Primary uncertainty resamples across the 6 motif-pair fold blocks ($N_{\text{boot}} = 2{,}000$; exact one-sided $2^6 = 64$ sign-flip $P = 0.0156$ [1/64] vs. sequence-only and $P = 0.0312$ [2/64] vs. $B$, agreeing with 2,000 Monte Carlo draws at $P = 0.015$ and 0.034). Descriptive two-way cluster bootstrap ($N_{\text{boot}} = 2{,}000$) and per-tetrad permutation (10,000) sensitivities appear below.

| Model / Contrast Comparison | $\Delta_{\text{bits}}$ (bits/tetrad) | 95% CI | $P$ (exact / MC) | Sym. AUROC (Acc.) |
|---|---|---|---|---|
| Sequence-only (3 seq. features) | +0.357 vs. chance | — | — | 1.000 (48/48) |
| 15-feature baseline $B$ (12 AF3/pose + 3 seq.) | +0.054 vs. chance | — | — | 0.802 (39/48) |
| Full $B \cup F$ (15 + 14 local geom.) | +0.715 vs. chance | — | — | 1.000 (48/48) |
| Full vs. Sequence-only (6 motif-pair blocks) | +0.358 | [0.156, 0.540] | 0.0156 / 0.015 | 1.000 vs. 1.000 |
| Full vs. Baseline $B$ ($\Delta_{\text{geom}}$, 6 blocks) | +0.661 | [0.214, 1.356] | 0.0312 / 0.034 | 1.000 vs. 0.802 |
| Sens.: Full vs. $B$ (two-way boot / per-tetrad) | +0.661 | [0.265, 1.267] | 0.0001 | 1.000 vs. 0.802 |
| Sens.: per-peptide disjoint over $B$ | +0.649 | [0.201, 1.423] | 0.0002 | 1.000 vs. 0.840 |
| Sens.: over AF3 confidence+pose alone | +0.927 | [0.397, 1.759] | 0.0002 | 1.000 vs. 0.734 |
| Corner-level geometry shuffle (25 seeds) | −0.057 med. (−0.103 mean) | — | — | — |

Table S5: **Univariate $2 \times 2$ tetrad contrast discrimination in Wang–Garcia B27 ($n = 48$ folded tetrads).** Signed means and medians evaluate $(2Z_t - 1)C(X)$ so positive values favor cognate tetrads unless marked [inv.] (shorter distance favors binding). Total heavy-atom contacts (+37.98 mean) trail CDR3$\beta$ contacts alone (+56.77 mean) because preferred pairings form slightly fewer contacts with the invariant CDR3$\alpha$ loop.

| Feature (units) | Block | Signed Mean | Signed Median | Sign Acc. | Sym. AUROC |
| --- | --- | ---: | ---: | ---: | ---: |
| CDR3$\beta$ < 4.5 Å heavy-atom contacts | Local 3D ($F$) | +56.77 | +60.50 | 95.8% | 0.998 |
| Nonpolar C–C < 4.5 Å contacts | Local 3D ($F$) | +20.04 | +16.00 | 93.8% | 0.992 |
| CDR3$\beta$ < 3.8 Å contacts | Local 3D ($F$) | +18.92 | +18.50 | 91.7% | 0.990 |
| P4–P8 bulge mean min. distance (Å; inv.) | Local 3D ($F$) | −3.54 | −0.86 | 93.8% | 0.976 |
| P4–P8 bulge contacted fraction | Local 3D ($F$) | +0.358 | +0.200 | 72.9% | 0.963 |
| Total < 4.5 Å heavy-atom contacts | Local 3D ($F$) | +37.98 | +34.00 | 89.6% | 0.961 |
| Peptide mean pLDDT (0–100) | Baseline ($B$) | +2.39 | +1.82 | 79.2% | 0.845 |
| Global ipTM (0–1) | Baseline ($B$) | +0.001 | −0.020 | 39.6% | 0.490 |
| AF3 ranking score (scalar) | Baseline ($B$) | −0.004 | −0.025 | 39.6% | 0.470 |

Table S6: **Biophysical energetic controls across SKEMPI-TCR (531 observations across 458 unique PDB–mutation pairs) and DynaTPH explicit-solvent dynamics (36,949 residue-pair rows across 256 complexes; three 40–50 ns replicates per complex, 38.4 $\mu$s cumulative).** Core-versus-surface comparisons are reported at both observation and PDB-cluster median levels (28 core vs. 12 surface PDBs). The 198 affinity-bearing DynaTPH complexes span 195 unique receptor–pHLA edges (173 TCRs, 132 pHLAs, 111 components), yielding $c_{\text{rank}} = 1$.

| Biophysical Stratum / Metric | $n$ | Median / $\rho$ | Context / Split | $P$-value |
| --- | ---: | ---: | ---: | ---: |
| SKEMPI core burial (COR) $\lvert\Delta\Delta G\rvert$ | 232 | 0.944 kcal/mol | IQR [0.431, 1.639] (28 PDBs) | — |
| SKEMPI support (SUP) $\lvert\Delta\Delta G\rvert$ | 78 | 1.110 kcal/mol | — | — |
| SKEMPI rim (RIM) $\lvert\Delta\Delta G\rvert$ | 116 | 0.422 kcal/mol | — | — |
| SKEMPI interior (INT) $\lvert\Delta\Delta G\rvert$ | 41 | 0.393 kcal/mol | — | — |
| SKEMPI surface (SUR) $\lvert\Delta\Delta G\rvert$ | 64 | 0.091 kcal/mol | IQR [0.000, 0.239] (12 PDBs) | $1.47 \times 10^{-22}$ (obs.) |
| SKEMPI PDB-cluster COR vs. SUR | 28 vs. 12 | — | PDB-level cluster medians | $2.21 \times 10^{-6}$ |
| SKEMPI cross-interface $\lvert\Delta\Delta\Delta G\rvert$ | 39 | 0.588 kcal/mol | 19 TCR–pep, 20 TCR–MHC | 0.0127 (cross > within) |
| SKEMPI within-side $\lvert\Delta\Delta\Delta G\rvert$ | 19 | 0.272 kcal/mol | — | — |
| DynaTPH CDR3$\beta$ crystal vs. MD | 197 | $\rho = +0.902$ | chain-matched (3 reps × 40–50 ns) | $5.49 \times 10^{-73}$ |
| DynaTPH CDR3$\alpha + \beta$ vs. MD | 197 | $\rho = +0.440$ | pooled crystal sum | $9.93 \times 10^{-11}$ |
| DynaTPH persistent / transient | 36,949 | 5.25% / 2.37% | 1,938 ($\geq 0.5$) / 877 (0.1–0.5) | — |
| DynaTPH MD sum vs. $\log_{10} K_d$ | 198 | $\rho = -0.069$ | uncrossed ($c_{\text{rank}} = 1$; $n = 179$: $-0.099$) | 0.336 |

Table S7: **Paired same-MSA inference-time template sensitivity (Templates-ON vs. Templates-OFF) across TCR3d-Pre21 and TCR3d-Post21 ($n = 22$ pairs) calibrated against experimental crystal remodeling and multi-seed dispersion floors.** Pairs are stratified by exact PDB release date relative to September 30, 2021 (19 both post-cutoff, 3 pre-cutoff; 15 single-residue and 7 multi-residue substitutions [4 peptide, 3 TCR CDR3]). Displacements are stratum medians (Å) in pHLA $\alpha_1\alpha_2$-aligned coordinates; Jaccard contact turnover is reported in percent (matching main text). $P_{\text{cos}}$ reports two-sided Wilcoxon signed-rank tests ($n \geq 5$). The 269-PDB row summarizes 2,690 Templates-ON pairwise comparisons across 5 diffusion samples within 1 seed.

| Stratum / Dispersion Floor | $n$ | Exp. Pep | Exp. $\beta$ | Exp. Jacc. | ON/OFF Pep | ON/OFF $\beta$ | ON/OFF Jacc. | ON/OFF cos | $P_{\text{cos}}$ |
| --- | ---: | ---: | ---: | ---: | ---: | ---: | ---: | ---: | ---: |
| All paired ON/OFF pairs | 22 | 0.303 | 0.426 | 14.6% | 0.321/0.331 | 1.197/1.024 | 29.0/30.4% | +0.136/+0.191 | 0.849 |
| Post-cut. all (> 2021-09-30) | 19 | 0.326 | 0.424 | 18.2% | 0.449/0.467 | 1.286/1.018 | 37.5/30.8% | +0.203/+0.209 | 0.860 |
| Post-cut. peptide mutants | 15 | 0.333 | 0.329 | 18.2% | 0.370/0.365 | 1.669/1.092 | 52.6/30.0% | +0.207/+0.294 | 0.599 |
| Post-cut. TCR mutants | 4 | 0.303 | 0.500 | 20.2% | 0.860/0.812 | 0.887/0.810 | 34.1/36.0% | −0.018/+0.004 | — |
| Pre-cut. ($\leq$ 2021-09-30) | 3 | 0.274 | 0.635 | 11.1% | 0.098/0.167 | 0.458/1.030 | 0.0/12.5% | +0.089/+0.132 | — |
| WT sham (3 PDBs × 3 seeds) | 9 | — | — | — | 0.306 (OFF) | 0.738 (OFF) | 58.3% (OFF) | — | — |
| Intra-seed (samples 0 vs. 1) | 32 | — | — | — | 0.172/0.180 | 0.713/0.602 | 11.8/13.9% | — | — |
| 269-PDB 5-sample (1 seed, ON) | 2,690 | — | — | — | 0.563 (ON) | 0.649 (ON) | — | — | — |

Table S8: **Single-study soluble SPR four-corner thermodynamic cycles in ATLAS A6 (PMID 23736024, Biacore SPR, 298.15 K; $n = 13$ cycles across 29 folded corner complexes and 78 shared-reference pairs).** Contrasts $C(\cdot) = X_{11} + X_{00} - X_{10} - X_{01}$ quantify epistatic coupling against experimental $\Delta\Delta\Delta G = C(\Delta G)$ (kcal/mol; negative values denote synergistic coupling). Column abbreviations: $C_{\alpha 3.8}$ and $|C_{\alpha 4.5}|$ denote signed $< 3.8\,\text{Å}$ and absolute $< 4.5\,\text{Å}$ CDR3$\alpha$–peptide heavy-atom contact contrasts, $C_{\text{CC}}$ denotes nonpolar carbon–carbon $< 4.5\,\text{Å}$ contact contrast, and $C_{\text{pLDDT}\alpha}$ denotes CDR3$\alpha$ pLDDT contrast. Signed LOOCV yielded RMSE 0.731 kcal/mol (Pearson $r = +0.157$) for $B \cup F$ and 0.842 kcal/mol ($r = -0.045$) for Baseline $B$, versus a leave-one-out training-mean RMSE of 0.764 kcal/mol (4.3% reduction; algebraic LOO-mean Pearson $r = -1.000$). Across all 25 non-constant univariate features (4 of 29 features in $B \cup F$ had zero variance on A6), signed-contrast correlations peaked at CDR3$\alpha$ pLDDT ($\rho = -0.780$, BH $q = 0.0413$), followed by lateral variable-domain center-of-mass position (TCR CoM $y$; $\rho = -0.725$; nonpolar C–C $< 4.5\,\text{Å}$ $\rho = -0.479$), while absolute-contrast correlations with $|\Delta\Delta\Delta G|$ peaked at $|C_{\alpha 3.8}|$ ($\rho = +0.638$, BH $q = 0.2749$; $|C_{\alpha 4.5}|$ $\rho = +0.406$).

| Pep. Mut. | TCR Mut. | Obs. $\Delta\Delta\Delta G$ | $\lvert\Delta\Delta\Delta G\rvert$ | $C_{\alpha 3.8}$ | $\lvert C_{\alpha 4.5}\rvert$ | $C_{\text{CC}}$ | $C_{\text{pLDDT}\alpha}$ | LOOCV Full |
| --- | --- | --- | --- | --- | --- | --- | --- | --- |
| L1A | A:Q30L | +0.164 | 0.164 | +0 | 1 | +2 | −0.119 | −0.493 |
| L1A | A:Q30V | −0.205 | 0.205 | +1 | 0 | −3 | +0.104 | −0.482 |
| Y5A | A:S100A | +0.651 | 0.651 | −1 | 1 | −3 | −0.564 | −0.297 |
| Y5A | A:S31A | −0.986 | 0.986 | −1 | 1 | −1 | +0.208 | −0.172 |
| Y5A | A:T93A | +0.391 | 0.391 | +1 | 2 | −5 | +0.086 | −0.434 |
| Y5A | B:P103A | −0.598 | 0.598 | +0 | 3 | −2 | −0.032 | +0.268 |
| Y5A | B:R102A | +0.137 | 0.137 | +0 | 0 | +3 | −0.027 | −0.529 |
| Y5A | B:R95A | −0.446 | 0.446 | +2 | 2 | +0 | −0.370 | −0.037 |
| Y5F | A:S31A | −1.026 | 1.026 | −1 | 1 | +1 | +0.267 | −0.284 |
| Y5F | B:R95A | +0.124 | 0.124 | +1 | 1 | −3 | −0.362 | −0.285 |
| Y8A | B:E30A | −1.883 | 1.883 | +3 | 2 | +6 | +0.574 | −0.472 |
| Y8A | B:L98A | −1.276 | 1.276 | +6 | 7 | +10 | +1.384 | −1.035 |
| Y8F | B:E30A | −0.694 | 0.694 | +3 | 0 | −5 | +0.442 | −0.954 |

Table S9: **Dataset and structural evaluation scope summary across all cohorts analyzed in this study.**

| Analytical Regime | Full Enumerated Cohort | Evaluated Structural / Statistical Scope | Validation Scope |
| --- | --- | --- | --- |
| Tier 1: Repertoire graphs (Woods–Altin; IMMREP23) | Three Woods–Altin panels (CRESTA, MHC-matched, IEDB) and 3,484 IMMREP23 pairs | All 199,960 + 1,433 + 1,620 + 3,484 pairs decomposed; 1,635 IMMREP23 same-HLA tetrads (549 corners) | 279 vertex-disjoint folds |
| Tier 2: Isogenic HLA-B*27:05 yeast library (Wang–Garcia B27) | 1,676 discordant tetrads spanning 181 peptides across 6 CDR3$\beta$ variants | 53 folded structural corners covering 10 peptides (48 tetrads across 9 peptides, 43 corners, cycle rank 29; 19.2C5 shared) | 6 motif-pair fold blocks (5 clusters) |
| Tier 2 (inventory): Fixed-HLA T-cell activation screens (Wang–Garcia; Yang) | 40 activation tetrads across 16 peptides × 9 crystal TCRs and 19 Yang 9-mers | Graph and tetrad inventory enumerated; de novo cofolding outside evaluated structural subset | Inventory reference only |
| Tier 3: Soluble thermodynamics & MD (ATLAS; SKEMPI-TCR; DynaTPH) | 29 enumerated ATLAS cycles across 4 systems; 531 SKEMPI obs (458 uniq.); 256 DynaTPH complexes | 13 single-study Biacore SPR A6 cycles folded (29 corner complexes; 3 smaller ATLAS systems unmodeled); all SKEMPI & DynaTPH analyzed | LOOCV (A6); cluster & descriptive tests |
| Tier 4: Crystallographic template sensitivity (TCR3d-Pre21 / Post21) | 317 Class I catalog entries (249 archived Class I PDBs); 222 peptide and 56 TCR candidate mutant pairs | 22 ON/OFF pairs audited by PDB release date (19 post-cutoff, 3 pre-cutoff; 15 single-residue, 7 multi-residue) plus 3 WT × 3 seeds | Paired fixed-MSA ablation; 3-seed sham |

[5] Nan Wang, Hugh Yeh, Ben Lai, Jason Perera, Kevin M. Jude, Isabel Risch, Joy Um, Xiaojing Chen, Xinyu Xiang, Chunyu Wang, Liu Daisy Liu, Xinbo Yang, Michael A. Paley, Aly A. Khan, and K. Christopher Garcia. Deep peptide recognition profiling decodes TCR specificity and enables disease-associated antigen discovery. *Nature Biotechnology*, 2026.

[11] Valerie Lin, Melyssa Cheung, Ragul Gowthaman, Maya Eisenberg, Brian M Baker, and Brian G Pierce. TCR3d 2.0: expanding the T cell receptor structure database with new structures, tools and interactions. *Nucleic Acids Research*, 53(D1):D604–D608, 2025.
